# E-cadherin engages PD-1 to suppress T cell functions and drive regulatory T cell differentiation

**DOI:** 10.64898/2026.12.04.771297

**Authors:** Puja Kumari, Partha Sarathi Mohanty, Subhasis Datta, Saumyadeep Goswami, Sayantan Shaw, Riddhiman Dhar, Dibyendu Samanta, Gayatri Mukherjee

## Abstract

Interaction of the immune checkpoint receptor PD-1 with its ligands PD-L1 and PD-L2 limits T cell functions. Here, we identify E-cadherin, an epithelial cell adhesion molecule, as a previously unrecognized ligand for PD-1 in mice and humans. Biophysical studies revealed micromolar-affinity binding between the membrane-distal ectodomains of E-cadherin and PD-1. E-cadherin utilizes the same N-terminal residues involved in its homophilic interactions and binds to a partially overlapping interface on PD-1 relative to PD-L1. A tetrameric E-cadherin probe binds to T cells proportionally to the level of PD-1 expression and T cells treated with E-cadherin were functionally inhibited. Importantly, both tetramer-binding and inhibitory effects of E-cadherin was abrogated in PD-1 knockout cells, demonstrating receptor-dependence. Transcriptomic analysis revealed induction of KLF2-associated regulatory networks. CD4 T cells indeed showed a FOXP3^+^ TGF-β^+^ regulatory phenotype when treated with E-cadherin. Moreover, upon coculturing with PD-L1^lo^ E-cadherin^hi^ cancer cells, the PD1^+^ CD4 T cells upregulated FOXP3 independently of PD-L1: PD-1 interaction. Together, these findings establish E-cadherin as an immunomodulatory PD-1 ligand, expanding the immune checkpoint network beyond classical interactions.

## Introduction

T cell co-stimulation is a fine-tuned process orchestrated by the engagement of the T cell receptor (TCR) with peptide-MHC complexes and the integration of costimulatory signals provided by antigen-presenting cells. To prevent excessive immune activation, this stimulatory cascade is counterbalanced by inhibitory receptors expressed on T cells, which interact with their corresponding ligands on antigen-presenting cells. These inhibitory pathways, often referred to as immune checkpoints, serve as critical brakes to restrain T cell-mediated immune responses and mitigate immunopathology (Sharpe & Abbas, 2006).

Among them, programmed cell death protein 1 (PD-1, CD279) is a central negative regulator of T cell signaling and is rapidly upregulated upon TCR engagement and activation (Francisco et al., 2010). PD-1 is a type I transmembrane receptor of the immunoglobulin superfamily (IgSF) containing an extracellular IgV domain, a transmembrane region, and a cytoplasmic tail with two tyrosine-based signaling motifs: an immunoreceptor tyrosine inhibitory motif (ITIM) and an immunoreceptor tyrosine-based switch motif (ITSM) (Ishida et al., 1992; Zhang et al., 2004). Upon ligand engagement, these motifs recruit phosphatases that attenuate TCR and CD28 signaling, resulting in reduced T cell proliferation, cytokine production, and effector function (Sharpe & Pauken, 2018). Together with its cognate ligands PD-L1 (B7-H1, CD274) and PD-L2 (B7-DC, CD273), the PD-1 axis plays a pivotal role in peripheral tolerance, regulation of tissue-specific immune responses, and prevention of immune-mediated pathologies (Keir et al., 2008; Pardoll, 2012).

Although immune regulation is primarily governed by classical immune receptors, emerging evidence indicates that several non-immune receptors also play pivotal roles in modulating immune responses. In this context, cadherins, best known for mediating calcium-dependent cell-to-cell adhesion, have emerged as important players in regulating immune responses. In particular, Epithelial cadherin or E-cadherin, has been shown to engage with receptors such as the integrin CD103 (αEβ7) (Cepek et al., 1994; Karecla et al., 1995) and the inhibitory receptor KLRG1 (Ito et al., 2006). The interaction of E-cadherin with CD103 promotes the retention of intraepithelial lymphocytes within the mucosal epithelium and, in the context of tumors, enhances the cytotoxic activity of CD103^+^ tumor-infiltrating T cells (Le Floc’h et al, 2007). In contrast, the interaction of E-cadherin with the inhibitory receptor KLRG1 on NK cells or subsets of T cells suppresses their effector functions (Gründemann et al., 2006; Tessmer et al., 2007) contributing to immune regulation in peripheral tissues and within the tumor microenvironment (TME) (Zeng et al., 2024).

Here, we report a previously unrecognized interaction between PD-1 and E-cadherin. E-cadherin, a member of the cadherin superfamily, consists of an extracellular domain with multiple cadherin repeats, a single-pass transmembrane domain, and a cytoplasmic domain that links to intracellular signaling complexes (Shapiro & Weis, 2009). While its role in maintaining epithelial integrity and adhesion is well established (Roy & Berx, 2008), its immunoregulatory functions are only beginning to be understood. Using biophysical and structural approaches, we characterized this interaction and mapped the binding interface. Functional studies using wild-type or PD-1 deficient mice demonstrated the PD-1-dependent inhibitory effect of E-cadherin on T cell activation and effector responses. Bulk transcriptomic profiling of E-cadherin treated cells revealed the involvement of KLF2 as a key transcription factor that regulates T cell function and migration. Given the central role of PD-1 in immune checkpoint regulation and the broad expression of E-cadherin in peripheral tissues, our findings reveal a previously unappreciated mechanism by which an epithelial adhesion molecule directly interacts with an important immune checkpoint pathway to modulate T cell responses.

## Results

### Surface Plasmon Resonance reveals E-cadherin as a binding partner of PD-1

A schematic of the domain organization of E-cadherin, PD-1, and PD-L1 used in this study is shown in Fig. 1a and provides a framework for subsequent analyses. The membrane-distal first two ectodomains (EC1–2) as well as the single membrane-distal ectodomain (EC1) of *Mus musculus* E-cadherin were expressed in *E. coli* as inclusion bodies. The proteins were successfully refolded and purified as monomers in solution using size-exclusion chromatography. The peak fractions of both proteins were run on an SDS-PAGE gel, indicating that the proteins are pure (Fig. 1b and c). The proteins were subjected to MALDI-TOF-MS for confirmation of molecular weight, and the assessment of molecular weight is consistent with the respective constructs used in the study (supplementary figure 1a and 1b). Likewise, the N-terminal IgV domain of PD-1 and PD-L1 eluted as a well-refolded, monodispersed peak, as shown by size-exclusion chromatography. For each of the purified proteins, the peak fractions were run on an SDS-PAGE gel, which suggests the presence of pure protein (Fig. 1d and e).

**Fig. 1.**
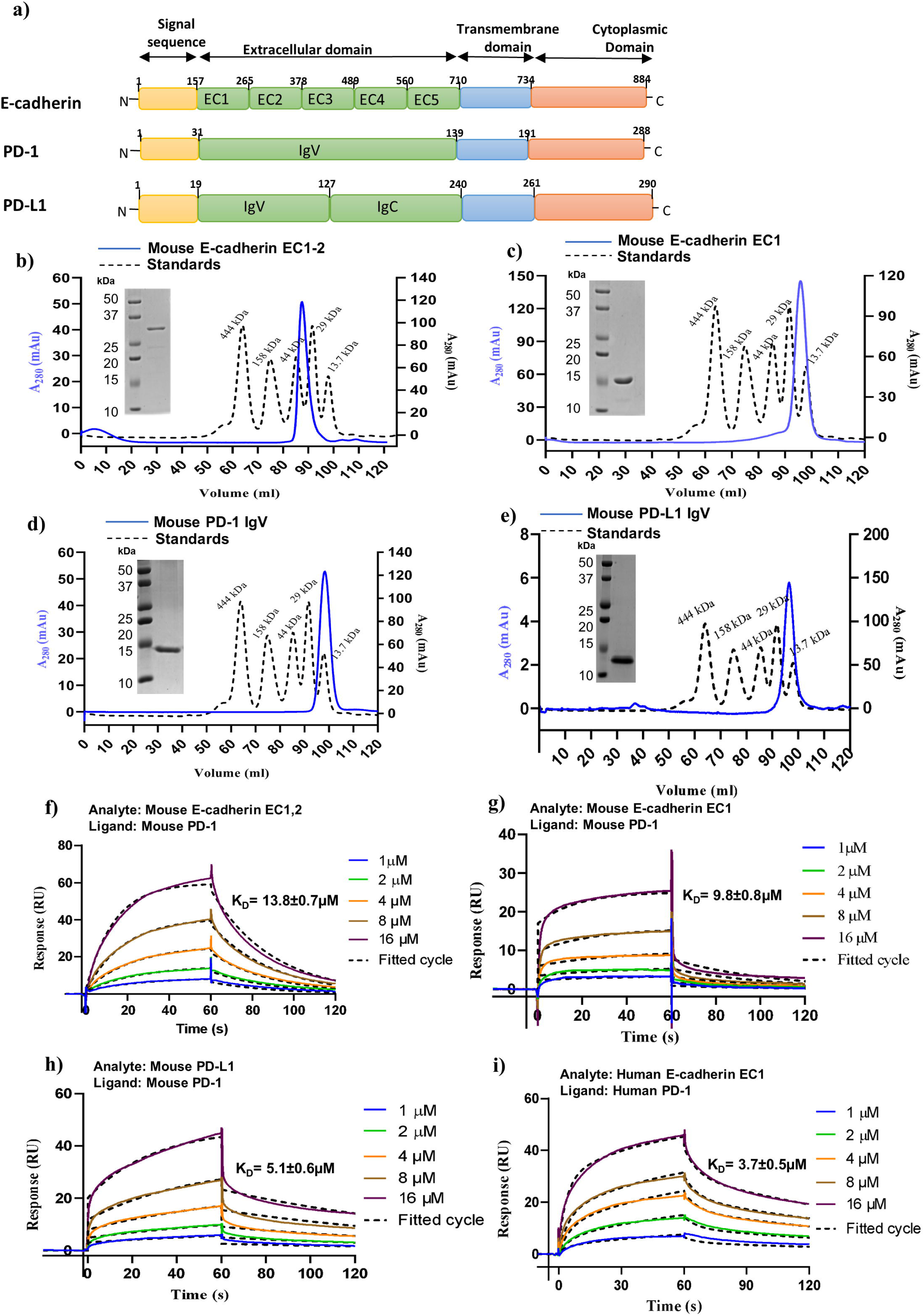
Biophysical characterization of E-cadherin and PD-1 interaction. (a) Domain organization of E-cadherin, PD-1, and PD-L1, highlighting the membrane-distal ectodomains used in this study. (b-e) Size-exclusion chromatography profiles and SDS-PAGE analysis of purified mouse E-cad EC1-2 (b), E-cad EC1 (c), PD-1 IgV (d), and PD-L1 IgV (e). The molecular weight standards for SEC are shown in dotted lines and their absorbance is plotted as a secondary y-axis. SDS-PAGE gel image of purified protein is shown (right lane) with the molecular weight standards (left lane). (f-h) Surface plasmon resonance (SPR) analysis showing concentration-dependent binding of immobilized mouse PD-1 IgV to E-cad EC1-2 (f), E-cad EC1 (g), and PD-L1 IgV (h). PD-1 binding to PD-L1 is consistent with previously reported affinities, supporting the overall reliability of these interaction analyses. (i) SPR analysis demonstrating concentration-dependent binding between human E-cad EC1 and human PD-1 IgV, indicating conservation of the interaction in humans.

SPR-based experiments were conducted to investigate the association of E-cadherin with PD-1. Initially, E-cadherin EC1-2 was injected as the analyte over the PD-1 immobilized sensor surface to examine their potential interaction. The experiment was conducted under near-physiological conditions in the presence of Ca²⁺, as cadherin-mediated adhesion is known to be calcium-dependent. We observed a concentration-dependent binding when varying concentrations (1µM-16µM) of E-cadherin (EC1-2) was injected over the PD-1 immobilized chip with a calculated equilibrium dissociation constant (K_D_) of 13.8±0.7 µM (Fig. 1f). In the reverse experiment, where E-cadherin (EC1-2) was immobilized and PD-1 was injected, a comparable K_D_ of 14.5±0.4µM was obtained (supplementary figure 1c), confirming the consistency of the interaction measurements.

Further, E-cadherin EC1 also showed a concentration-dependent binding when increasing concentrations (1µM-16µM) were injected over an PD-1 immobilized surface, yielding an equilibrium dissociation constant (K_D_) of 9.8 ± 0.8 µM (Fig. 1g). This result indicates that the N-terminal ectodomain of E-cadherin (henceforth referred to as E-cad) is sufficient to interact with the PD-1 IgV domain. Also, it implies that the interaction is independent of Ca^2+^, which is typically required for homophilic interactions among cadherin superfamily members. As a reference, SPR analysis of PD-1 interaction with PD-L1 IgV yielded a K_D_ of 5.1 ± 0.6 μM (Fig. 1h), consistent with previously reported values (Zhang et al., 2004). Using a similar approach, the human E-cad EC1 and PD-1 IgV were overexpressed, refolded, and purified using size exclusion chromatography, yielding monodisperse, well-refolded proteins (supplementary figure 1d and 1e). PD-1 was immobilized on a CM5 sensor chip, and increasing concentrations of E-cad (1–16 µM) showed a concentration-dependent binding response, with a K_D_ of 3.7 ± 0.5 µM (Fig. 1i), indicating a micromolar affinity similar to that observed for its mouse counterparts.

### E-cad interacts with PD-1^+^ T cells independently of its homophilic interaction or heterophilic interaction with KLRG1

To assess whether this interaction was biologically relevant, a C-terminal AviTag™ was cloned onto the E-cad construct for subsequent Biotinylation. The biotinylated E-cad was then tetramerized using PE-conjugated streptavidin and employed as a high-avidity probe in flow-cytometry based cell-binding assays. First, splenocytes from wild-type C57BL/6 mice or syngenic PD-1 KO mice were activated with anti-CD3 and anti-CD28 mAbs for 72 h, and E-cad-tetramer binding was assessed by Flow cytometry. While the E-cad tetramer showed demonstrable binding to the PD-1^+^ wild type splenocytes, such binding was completely abrogated in the PD-1 KO cells (Fig. 2a), thus showing receptor dependence of this interaction.

**Fig. 2.**
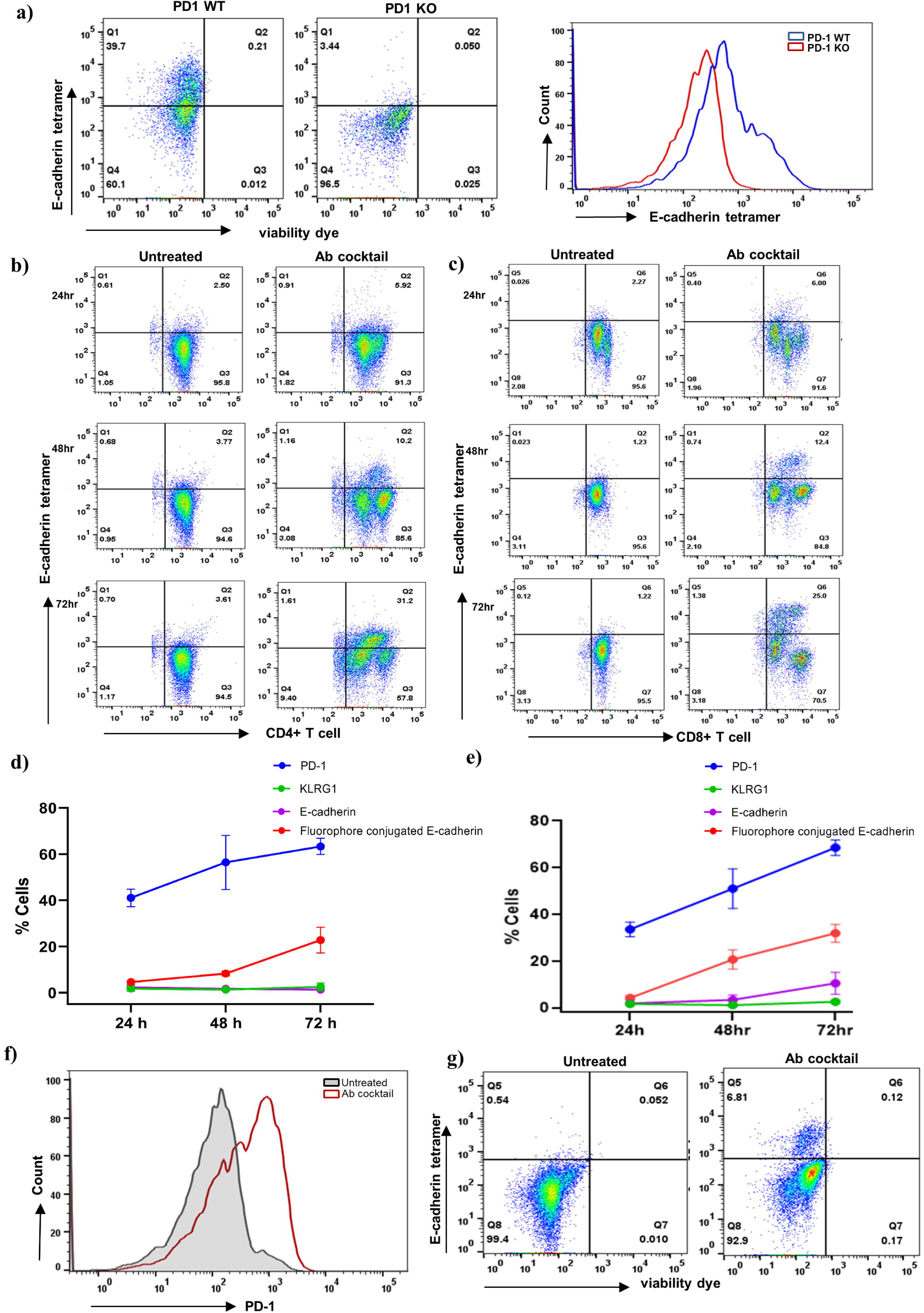
Cell-based studies demonstrate binding of E-cad to PD-1 on T cells independently of KLRG1 or E-cadherin. (a) Representative dot plots and histograms demonstrating binding of a high-avidity fluorophore-labelled E-cad tetrameric probe specifically to PD-1^+^ WT splenocytes activated with anti-CD3 and anti-CD28 mAbs for 72h while showing no demonstrable binding to similarly activated PD-1 KO splenocytes (b, c) Representative dot plots showing binding of the E-cad tetramer to sorted splenic CD4^+^ and CD8^+^ T cells activated with anti-CD3 and anti-CD28 mAbs for 24 h to 72 h (d, e) Line graphs showing percent (%) of CD4^+^ and CD8^+^T cells expressing PD-1 (blue line), KLRG1 (green line) and E-cadherin (purple line) across indicated time points. Percent CD4+ (d) or CD8+ (e) T cells binding to the E-cad tetramer (red line) is proportional to PD-1 expression across the different time points. Data are shown as mean (± SEM) from multiple biological replicates (n=3) (f) Flow cytometric analysis of the expression of PD-1 on human CD4^+^ T cells magnetically sorted from PBMCs and stimulated with anti-CD3 and anti-CD28 mAbs for 72 h (filled histogram-Untreated, open histogram-Ab cocktail). (g) Representative dot plot showing binding of a high-avidity fluorophore-labelled human E-cad tetramer to activated CD4^+^ T cells 72 h post activation.

Next, purified splenic CD4^+^ and CD8^+^ T cells, which show time-dependent upregulation of PD-1 expression upon activation (supplementary figure 2a and 2b), were probed for tetramer binding and it was found that the binding of the tetramerized E-cad probe increased proportionally with PD-1 expression on these cells (Fig. 2b, c). The absence of KLRG1 and E-cadherin expression on the anti-CD3/anti-CD28 mAb-stimulated CD4^+^ and CD8^+^ T cells confirmed that the E-cad tetramer binding was independent of E-cadherin: KLRG1 interaction or E-cadherin: E-cadherin homophilic interaction. (Fig. 2d and 2e; supplementary figure 2c-f).

Importantly, when CD4^+^ T cells isolated from peripheral blood of healthy human donors were activated with anti-CD3 and anti CD28 mAbs, these CD4^+^ T expressed PD-1 (Fig. 2f) and showed a concomitant binding to human E-cad tetramer (Fig. 2g). Like the murine T cells, the human CD4^+^ T cells also did not exhibit any significant expression of E-cadherin or KLRG1 (supplementary figure 2g and 2h). Thus, the E-cad: PD-1 interaction, as suggested by the SPR assays, is a biologically relevant interaction in humans as well.

### E-cad mediated inhibition of CD4^+^ T cells is dependent on PD-1 expression

To investigate whether the binding of the E-cad tetramer to PD-1^+^ splenocytes resulted in any functional perturbation, purified murine splenic CD4^+^ T cells were stimulated with anti-CD3 /anti-CD28 mAbs in the presence or absence of increasing concentrations of E-cad for 48 h. A dose-dependent decrease in IL-2 secretion was observed, indicating a suppression of T cell activity. Based on these results, an effective concentration of 30 μg/ml E-cad was selected for all subsequent experiments. In parallel, treatment with PD-L1 resulted in a significant and dramatic decrease in IL-2 secretion at concentrations as low as 5 μg/ml, consistent with the potent PD-L1 mediated inhibition of T cell activation (Fig. 3a). A concomitant decrease in the expression of the T cell activation marker, CD25, was seen in these splenocytes. A similar, albeit much more pronounced reduction in CD25 expression was recorded upon treatment with PD-L1 (Fig. 3b). Notably, both treatments failed to show any reduction in CD25 expression on splenocytes isolated from PD-1 KO mice; thus demonstrating PD-1 dependence of this novel interaction (Fig. 3b).

**Fig. 3.**
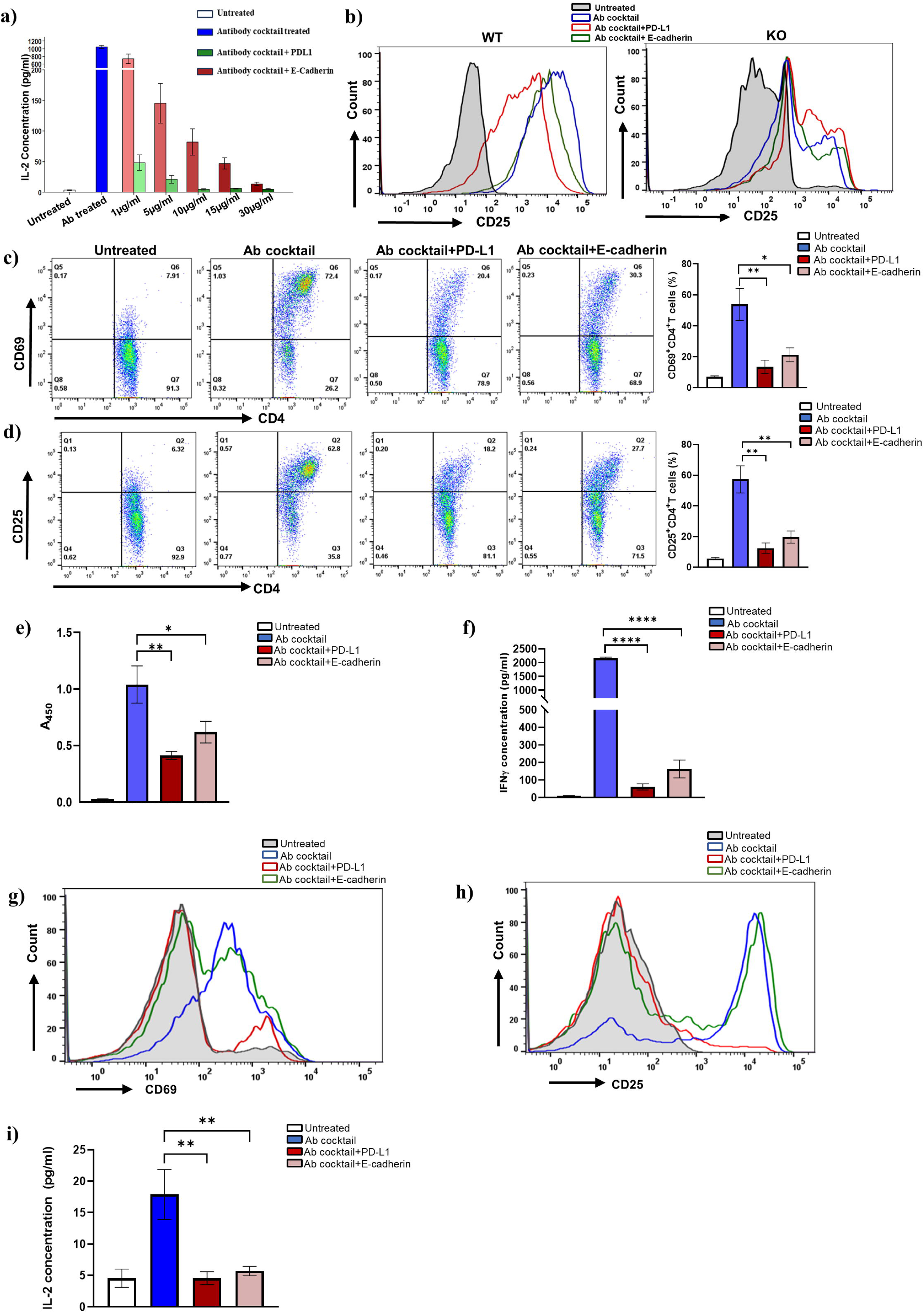
E-cad impairs activation, proliferation, and effector functions of CD4+ T cells. (a) Dose-dependent decrease in IL-2 secretion by activated CD4^+^ T cells upon treatment with PD-L1 or E-cad, respectively as measured by ELISA. (b) Flow cytometry histograms showing reduced CD25 expression in activated WT splenocytes (left panel) upon PD-L1 or E-cad treatment, while no such reduction was observed in the PD-1 knockout splenocytes (right panel). (c, d) Representative flow cytometry dot plots along with bar graph showing reduction in the percentage (Mean ±SEM)) of CD69^+^ (upper panel) or CD25^+^ (lower panel) CD4^+^ T cells 48h after stimulation in the presence or absence of PD-L1 or E-cad as indicated. (e) BrdU incorporation assay shows a decreased proliferative capacity of E-cad-treated CD4^+^ T cells compared to the Ab-treated controls. (f) Quantification of IFN-γ production by activated CD4^+^ T cells, showing decreased cytokine production in the presence of E-cad. (g,h) Representative histograms show reduced expression of CD69 (g) and CD25 (h) by CD4^+^ T cells isolated from human PBMCs and stimulated with anti-CD3/anti-CD28 antibodies in absence or presence of E-cad (green line) or PD-L1 (red line). (i) ELISA showing reduced IL-2 secretion by E-cad-treated or PD-L1-treated CD4^+^ T cells, under similar culture conditions. Data are shown as mean ± SEM. All experiments were performed with independent biological replicates (n = 3). Statistical significance was assessed using one-way ANOVA (*p < 0.05, **p < 0.01, ***p < 0.001, and ****p < 0.0001).

Next, we wanted to investigate the effect of E-cad-treatment on the CD4+ and CD8+ T cells to check whether the effects seen on whole splenocytes is preferentially contributed by either T cell subset. To this end, we sorted CD4+ T cells and treated them with E-cad in presence of the activating stimuli of anti-CD3 and anti-CD28 mAbs, and found significant reduction in the expression of both CD69 and CD25, 48 h post stimulation, indicating impaired activation in these cells (3c and 3d). In agreement to these observations, we found a significant reduction in CD4^+^ T cell proliferation as compared to the antibody-stimulated cells (Fig. 3e). In addition, E-cad treatment markedly diminished the secretion of IFN-γ by the activated CD4^+^ T cells (Fig. 3f). These results collectively demonstrated that PD-1 engagement by E-cad on CD4^+^ T cells suppresses activation, proliferation and effector functions of these cells leading to an overall attenuation of proinflammatory responses by these cells.

In order to investigate whether the effect of PD-1: E-cad interaction seen with murine cells, extended to humans, we activated CD4^+^ T cells magnetically sorted from freshly isolated PBMCs of healthy human subjects with anti-CD3 and anti-CD28 mAbs in presence or absence of human(h) E-cad or hPD-L1. As seen with murine CD4^+^ T cells, E-cad treatment resulted in reduced expression of activation markers CD69 (Fig. 3g) and CD25 (Fig. 3h), albeit the extent of inhibition was less than that seen with human recombinant PD-L1. Importantly, E-cad treatment of activated human CD4^+^ T cells resulted in significant decrease in IL-2 secretion as well (Fig. 3i), thus establishing the inhibitory effect of E-cad: PD-1 interaction on T cell function in humans.

### The effector as well as cytotoxic functions of CD8^+^ T cells are impaired upon treatment with E-cad

To determine whether the effect of E-cad treatment on CD4^+^ T cells applied to CD8^+^ T cells as well, we treated OT-1 CD8^+^ T cells with the same concentration of E-cad for 48 h in the presence of anti-CD3 and anti-CD28 mAbs. A significant reduction in the expression of CD69 and CD25 activation markers on these cells, compared to the antibody-stimulated control, was observed indicating attenuated CD8^+^ T cell activation. (Fig. 4a and b). Consistent with this observation, the E-cad-treated CD8^+^ T cells showed reduced proliferative ability, (Fig. 4c) and a significant decrease in IFN-γ production (Fig. 4d). Together with reduced IL-2 levels (Fig. 4e), these findings demonstrate that E-cad suppresses key pro-inflammatory effector functions of CD8^+^ T cells in a manner comparable to its effects on CD4^+^ T cells.

**Fig. 4.**
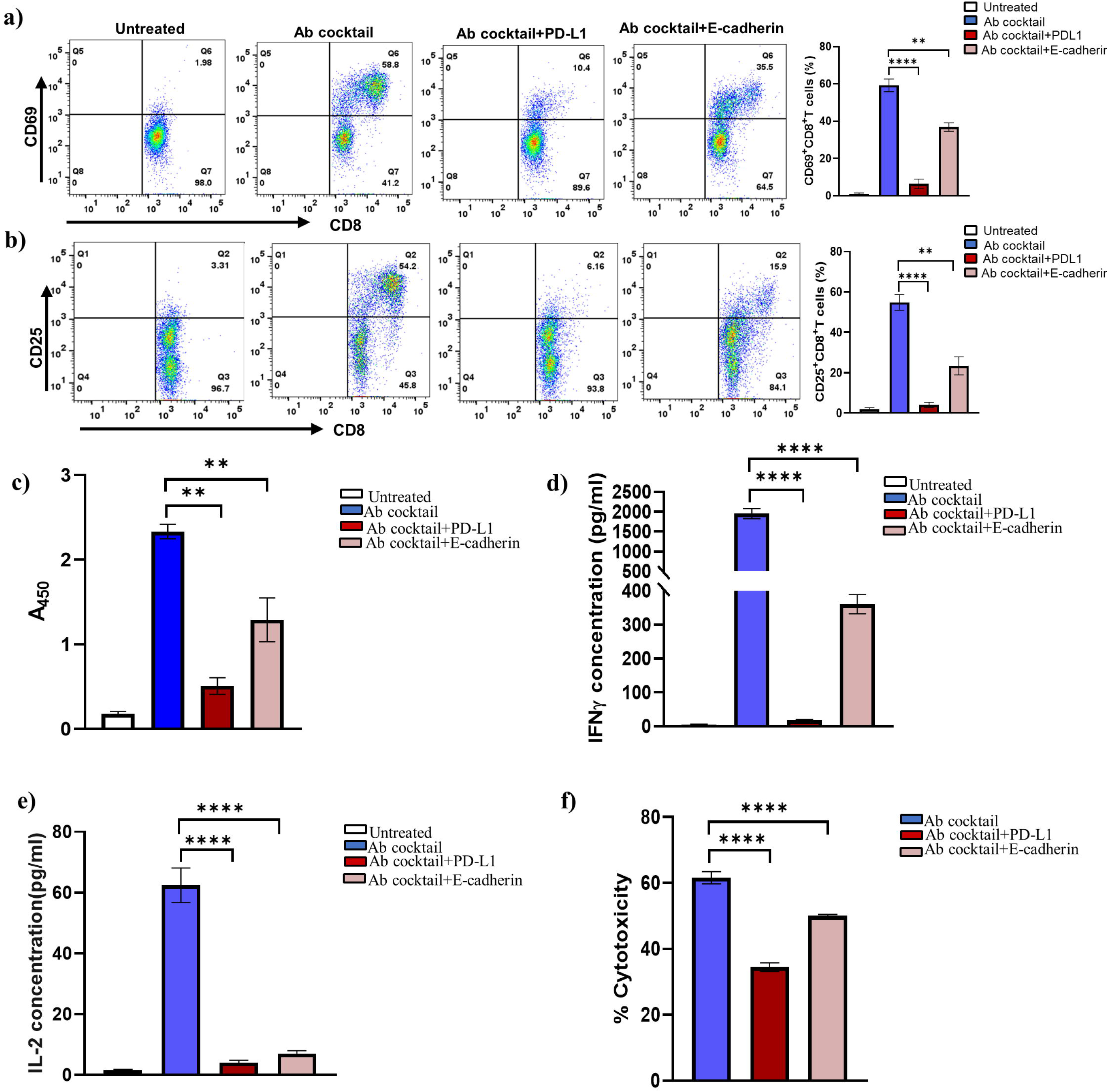
E-cad impairs activation, proliferation, and effector functions of CD8^+^ T cells. (a,b) Purified OT-1 CD8^+^ T cells similarly stimulated in presence or absence of E-cad as the CD4^+^ T cells described above show decrease in the expression of activation markers CD69 and CD25. (c) BrdU incorporation assay showing diminished proliferation of CD8^+^ T cells activated in presence of E-cad (d,e) Quantification of IFN-γ and IL-2 secretion by ELISA showed reduced levels of secretion of both cytokines by the OT-1 CD8^+^ T cells following 48 h stimulation in presence of E-cad. (f) OT-1 CD8^+^ T cells activated for 96 h in the presence or absence of E-cad were co-cultured with ovalbumin-expressing target cells (B16-F10-Ova) at a 1:1 effector: target ratio for 6 h. The cytotoxicity of the CD8^+^ T cells was measured by LDH release from target cells and demonstrated reduced cytotoxicity by the E-cad-treated cells. Data are shown as mean ± SEM. All experiments were performed with independent biological replicates (n = 3). Statistical significance was assessed using one-way ANOVA (*p < 0.05, **p < 0.01, ***p < 0.001, and ****p < 0.0001).

Given the central role of IFN-γ in regulating CD8^+^ T cell mediated cytotoxicity, we next assessed whether E-cad influences cytolytic function. OT-1 CD8^+^ T cells activated with anti-CD3/anti-CD28 monoclonal antibodies and differentiated for 96h efficiently induced the generation of cytotoxic T lymphocytes capable of lysing antigen-specific B16-F10-Ova target cells. However, the cells cultured in the presence of E-cad showed a reduced cytotoxic capacity (Fig. 4f), suggesting that the engagement of PD-1 by E-cad compromises the effector functions of the CD8^+^ T cells as well.

### Transcriptomic profiling reveals a restrained and regulatory transcriptional program induced by E-cad in CD4 T cells

Bulk RNA-seq analysis of CD4^+^ T cells treated with E-cad or PD-L1 for 48h was performed, including controls to assess the transcriptomic changes following treatment. We observed that E-cad and PD-L1-treated samples were located closely on the 2– and 3-dimensional principal planes, suggesting a distinct gene expression pattern in the treated samples (Fig. 5a, b). The cumulative variance explained by each principal component was further assessed (supplementary figure 3a). The closeness among samples was examined using a distance map based on Euclidean distances. Distinct branching patterns in the map revealed differential gene expression profiles between the E-cad-treated and PD-L1-treated groups. Notably, E-cad-treated samples were positioned closer to the control (antibody-treated T cells) than the PD-L1-treated samples, suggesting a comparatively restrained transcriptional response (Fig. 5c).

**Figure 5.**
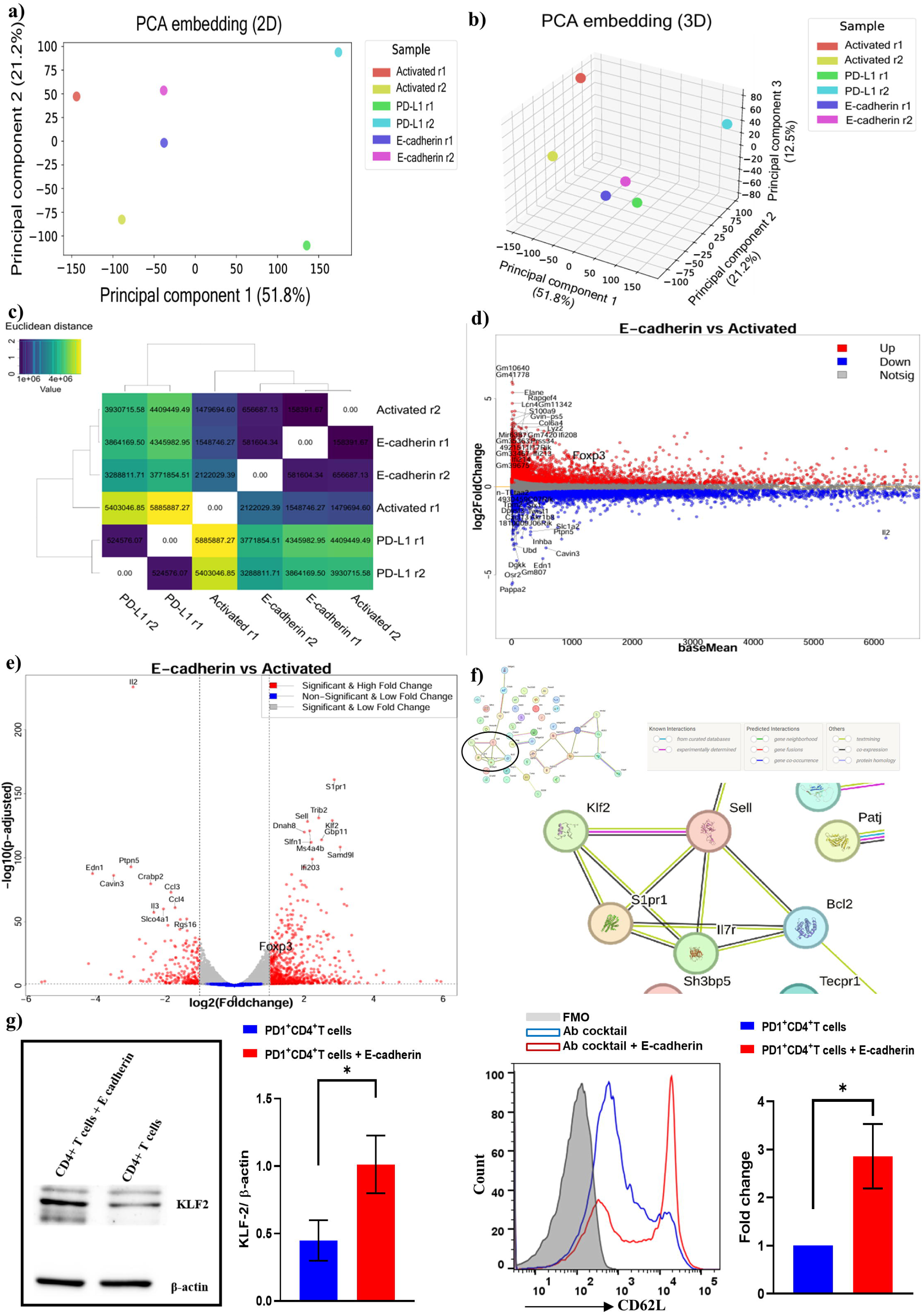
Transcriptomic profiling reveals distinct T cell signaling pathways downstream of E-cad-mediated PD-1 engagement. (a,b) Principal component analysis (PCA) captures divergent gene expression profiles of E-cad and PD-L1 treated samples compared to control. The samples are coloured on 2D (a) and 3D PC embeddings (b) according to their treatment. (c) Heatmap showing Euclidean distances calculated from gene expression profiles of the samples. Row and column Dendrograms show clustering of samples according to gene expression profile. The colour scale on the top-left corner depicts the distance encoding. (d) M-A plot shows differentially expressed genes between E-cad and control. Positive and negative log2 fold change indicates upregulated and downregulated genes in E-cad treated samples compared to control. Non-significant differentially expressed (p-adjusted > 0.05) genes are coloured in grey whereas, significant differentially expressed (p-adjusted < 0.05) genes are coloured in blue. (e) Volcano plot showing differentially expressed genes between E-cad and control. Genes coloured in red show significant difference in expression (p-adjusted < 0.05) and absolute log2 fold change of 1 or more. The rest of the genes are shown in grey. w) The top 10 significantly differentially expressed genes that lie beyond the fold change cut-off are marked in the plot. (f) STRINGDB based PPI network shows a network hub including genes like S1PR1, SELL, BCL2 and KLF2 which are key genes previously implicated in T cell migration, survival, and regulatory programs. (g) E-cad-treated CD4^+^ T cells stimulated with anti-CD3/anti-CD28 antibody cocktail showed increased KLF2 expression by western blot (left) and CD62L expression by flow cytometry (right). Data are shown as mean ± SEM. All experiments were performed with independent biological replicates (n = 3). Statistical significance was assessed using student’s t test (*p < 0.05, **p < 0.01, ***p < 0.001, and ****p < 0.0001).

We further investigated the pathways that are triggered by CD4^+^ T cells upon E-cad treatment. To do so, we first performed differential gene expression analysis between E-cad-treated samples and controls, and identified significantly differentially expressed genes (p-adjusted < 0.05, Benjamini-Hochberg correction (Fig. 5d)). Further, we identified highly significant differentially expressed genes with absolute log2 fold change greater than one. Notably, the genes S1pr1, Klf2, Sell, and Grbp2 were among the top upregulated genes. On the other hand, IL-2 showed very high significance but was downregulated in E-cad-treated samples. In addition, Ptpn5, Il3, Crabp2, Edn1, and Cavin3 were among the top downregulated genes in these samples (Fig. 5e).

Protein-protein interaction network analysis of the top 50 upregulated genes using STRINGDB revealed a highly interconnected hub centered on KLF2, S1PR1, SELL, and BCL2 (Fig. 5f). These genes are integral to FOXO-dependent signalling, T cell chemotaxis, migratory restraint, and survival. This suggests that E-cad-mediated PD-1 engagement promotes a transcriptional state associated with reduced activation and a regulatory or quiescent phenotype with KLF2 as a key transcriptional regulator. Western blot analysis of KLF2 expression confirmed its upregulation at the protein level. Similarly, the upregulated mRNA level of *Sell* was reflected in the overexpression of CD62L or L-selectin in the E-cad-treated cells (Fig. 5g)

To further characterize pathway-level changes, we performed Gene Ontology enrichment analysis on upregulated (log_2_ fold change > 1, p-adjusted < 0.05) and downregulated (log_2_ fold change < −1, p-adjusted < 0.05) genes. The pathways associated with AIM2 complex assembly were enriched in E-cad-treated samples (Fig. 6a). While AIM2 signaling is classically linked to innate immune inflammasome activation, emerging evidence indicates that AIM2-associated pathways in T cells can modulate activation thresholds, cytokine responses, and immune regulation independently of canonical inflammasome-mediated cell death. AIM2 has been reported to play an inflammasome-independent T cell intrinsic effect on T reg function, attenuating AKT-mTOR pathway and increasing T cell stability during inflammation (Chou, WC et al., 2021). The enrichment of this pathway that has a complex role in autoimmune disorders and cancer (Zhu et al., 2021; Yu et al., 2024) therefore suggests engagement of immune-regulatory signaling rather than inflammasome activation per se.

**Figure 6.**
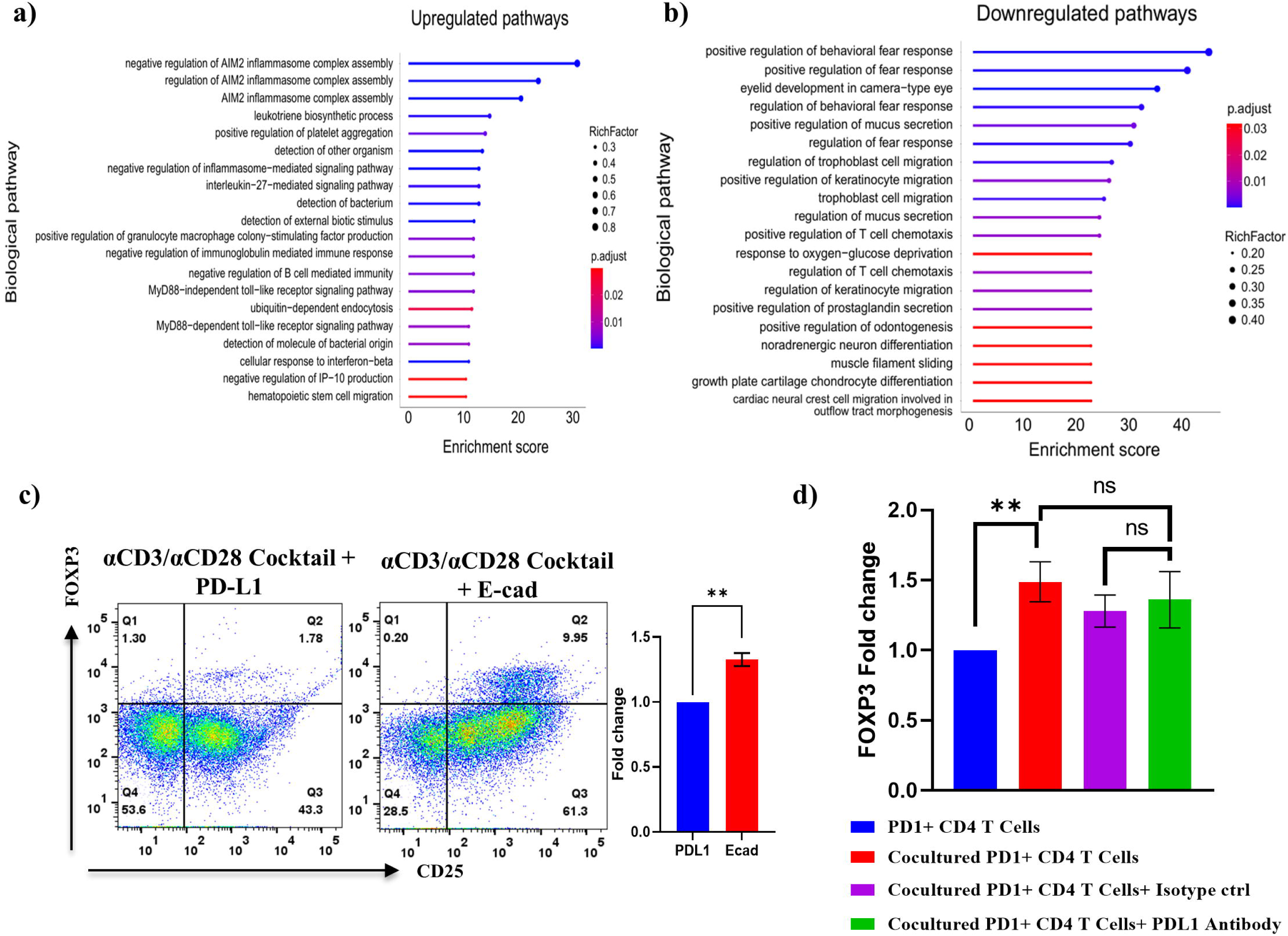
Characterization of pathway level changes induced by PD-1: E-cad interaction and in vitro validation of regulatory phenotype. (a,b) Top 20 upregulated and downregulated pathways in E-cad treated samples. Enrichment score in x-axis shows the fold enrichment of these pathways and the pathways are colored according to their significance (p-adjusted, Benjamini-Hochberg). Rich factor indicates the ratio between the number of genes from our dataset to the number of genes that are associated with that pathway in the GO database. (c) CD4^+^ T cells treated with E-cad, but not PD-L1, showed increased expression of FOXP3 by Flow cytometry. (d) PD-1^+^ CD4^+^ T cells cocultured with E-cadherin^hi^ PD-L1^Lo^ 4T1 cells show increased expression of FOXP3 independently of PD-L1: PD-1 interaction.

In addition, pathways related to IL-27-mediated signaling and negative regulation of immune responses were enriched, consistent with a restrained CD4^+^ T cell activation state (Do J et al., 2017). Pathways annotated as B-cell- or immunoglobulin-mediated immune responses were also detected but likely reflect indirect regulatory transcriptional programs in CD4^+^ T cells rather than direct involvement in humoral immunity.

Conversely, pathways associated with cellular migration and motility, including T cell chemotaxis, were found to be significantly downregulated in the E-cad-treated CD4^+^ T cells compared to controls (Fig. 6b). This observation aligns with the upregulation of KLF2 and S1pr1 and suggests alterations in migratory potential of these cells. Further analysis of enriched molecular functions supported these findings as well (supplementary figure 3b and 3c). In sum, these transcriptional changes suggested a shift toward a regulatory T cell-like state, which we next examined at the phenotypic level.

### E-cad promotes differentiation of CD4 T cells toward a FOXP3 CD25 regulatory phenotype

To functionally validate the regulatory transcriptional program identified by RNA-seq, we assessed whether E-cad treatment promotes differentiation of CD4^+^ T cells toward a regulatory phenotype. To this end, purified CD4^+^ T cells were treated with either E-cad or PD-L1 for 96 h and subsequently analysed by flow cytometry. E-cad treatment resulted in a robust increase in the frequency of CD25^+^ FOXP3^+^ cells compared to the PD-L1-treated cells, indicating preferential differentiation of a regulatory T cell-like phenotype by E-cad (Fig. 6c). A simultaneous increase in TGF-β expression was also noted in the E-cad treated cells (supplementary figure 3d). Upon closer inspection of the differential gene expression, we found FOXP3 to be upregulated with a log2 fold change (1.132) and p-adjusted values (5.42e-22), further corroborating the in vitro observation.

Furthermore, coculturing E-cadherin^hi^ PD-L1^Lo^ 4T1 cells with PD-1^+^ CD4^+^ T cells resulted in significant upregulation of FOXP3, independently of PD-L1: PD-1 interaction as blocking PD-L1 with an anti-PD-L1 mAb did not abrogate the observed upregulation in FOXP3 expression (Fig. 6d)

### The membrane-distal N-terminal residues of E-cad participate in its heterophilic interaction with PD-1

To define the molecular interface of the E-cad: PD-1 interaction, the heterodimeric complexes were analysed to identify the key contributing residues of both binding partners (Fig. 7a, d). In type I classical cadherins, the N-terminal conserved residues Trp2, Ile4, Pro5, Pro6, are essential for adhesive homodimerization (Shapiro et al, 1995). To check whether these residues also contribute to PD-1 binding, each of these residues was individually mutated to alanine (W2A, I4A, P5A, P6A).

**Figure 7.**
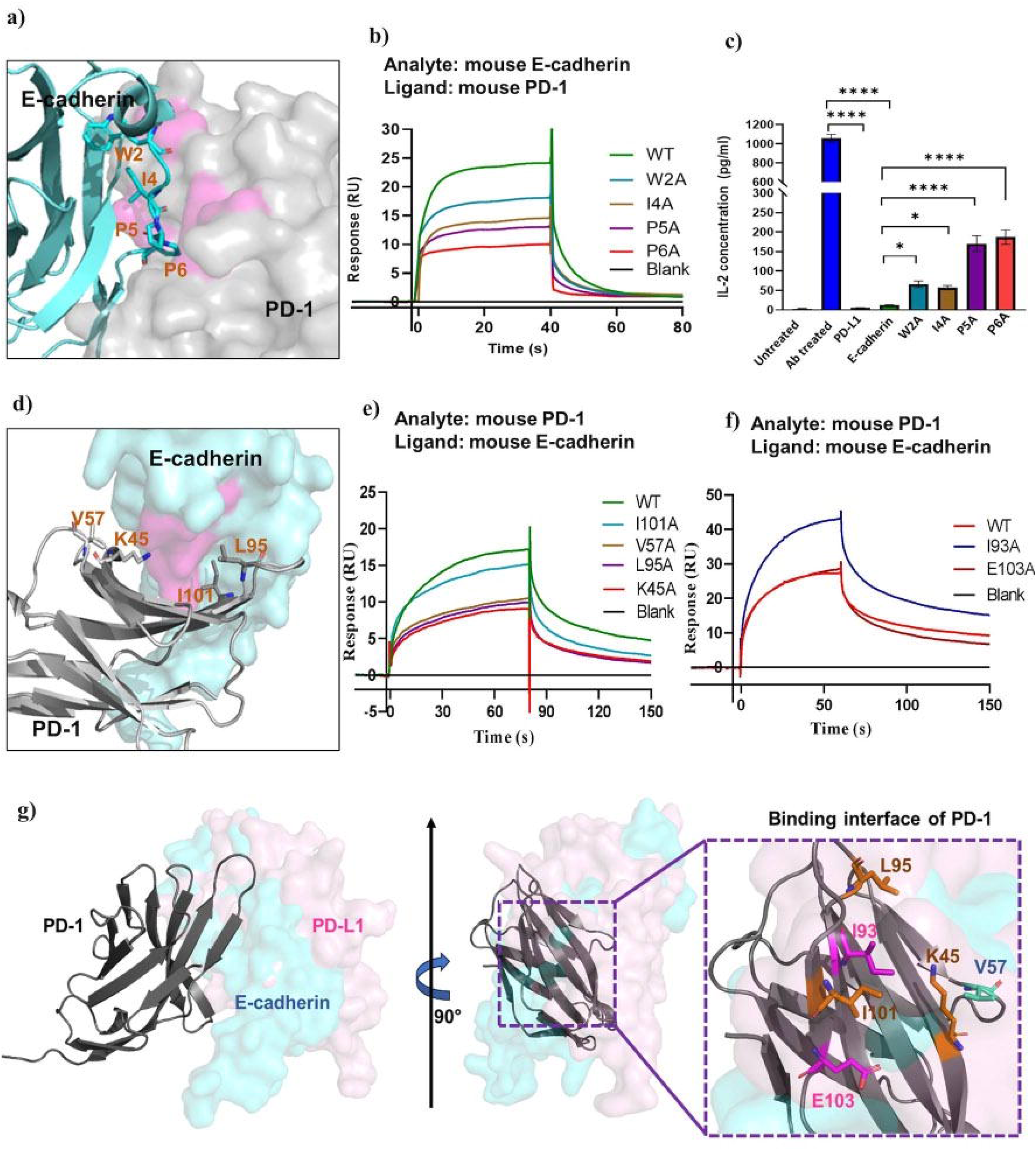
Characterization of E-cad: PD-1 binding interface. (a) The N-terminal residues of E-cadherin, specifically the Trp2, Ile4, Pro5, Pro6 (represented by sticks) shows interaction with its receptor, PD-1 (surface view) as observed in the modelled complex. (b) SPR analysis demonstrating reduced binding responses of E-cadherin mutants (10 μM) to immobilized PD-1 compared with wild-type E-cad. (c) A similar observation where there is a partial restoration of IL-2 secretion by the E-cadherin mutants as compared to the wild-type, suggesting that the mutations abrogate the inhibitory effect of E-cadherin on activated CD4^+^ T cells. The experiments were performed with multiple biological replicates (n = 3). Statistical significance was assessed using one-way Anova (*p < 0.05, **p < 0.01, ***p < 0.001, and ****p < 0.0001). (d) Structural model highlighting PD-1 residues Lys45, Val57, Leu95, and Ile101 (sticks) involved in interaction with E-cad (surface representation). (e) SPR analysis showing reduced binding of E-cad to PD-1 mutants (K45A, V57A, L95A), and slight reduction with the I101A mutant, compared with wild-type PD-1. (f) SPR-based interaction studies with two additional PD-1 mutants (I93A and E103A) to immobilized E-cad shows a similar or no decrease in response as compared to the wild-type PD-1. (g) Ligand-binding surface of PD-1 highlighting residues involved in PD-L1 binding (purple), E-cad binding (green), and residues shared between both interactions (brown). Residues are shown as sticks.

Upon generation of successful mutants, they were further overexpressed, refolded, and purified. The elution profiles of all the mutants overlapped well with the same wild-type protein, suggesting that overall structural and solution properties of the mutants were preserved (supplementary figure 4a). SDS-PAGE of the peak fractions confirmed the purity of the proteins (supplementary figure 4b). SPR-based studies with the E-cad mutants (W2A, I4A, P5A, P6A) as analytes showed decreased response for all the mutants as compared to the wild-type protein (Fig. 7b). Consistent with the biophysical findings, functional assays showed that the treatment of activated CD4^+^ T cells with the mutants, especially P5A and P6A could at least partially reverse the suppressive effect of wild-type E-cad EC1 as evidenced by increased secretion of IL-2 (Fig. 7c). Together, these data indicate that E-cad engages PD-1 through a binding interface that largely overlaps with its homodimerization interface.

### PD-1 Residues for E-cad Binding Overlap with the PD-1: PD-L1 Interface

To identify the complementary binding surface of PD-1, structure-guided mutagenesis was performed based on the Alphafold3-predicted E-cad: PD-1 complex. A series of PD-1 mutants (K45A, V57A, I93A, L95A, I101A, E103A), predicted to be contributing in ligand engagement were generated. All the above PD-1 mutants exhibited elution profiles comparable to the wild-type protein (supplementary figure 4c and 4e), indicating that folding and solution behavior were preserved. Further, the purity of these proteins was verified by SDS-PAGE (supplementary figure 4d and 4f).

SPR analysis revealed that the K45A, V57A, and L95A mutants exhibited significantly reduced binding responses compared with wild-type PD-1, whereas the I101A mutant showed a binding response largely comparable to the wild type, with only a slight reduction (Fig. 7e). In contrast, the E103A and I93A mutants displayed no reduction on binding (Fig. 7f). Notably, residues K45, I93, L95, I101, and E103 have previously been identified as key contributors to PD-L1 binding as well as PD-L2 binding (Zhang et al., 2004; Lázár-Molnár et al, 2008). The observed reduction in E-cad binding for a subset of these PD-L1 contact residues (K45, L95 and possibly I101) and involvement of V57, a residue uniquely involved in the PD-1: E-cad interaction, therefore suggests that E-cad and PD-L1 engage PD-1 through partially overlapping but non-identical molecular interfaces (Fig. 7g).

Taken together, these data unequivocally show that E-cad interacts with PD-1 via its EC-1 domain, utilizing conserved N-terminal residues that are also crucial to cadherin homophilic interactions, and that this binding partially overlaps with the canonical PD-L1 binding interface on PD-1.

## DISCUSSION

PD-1 is one of the most extensively characterized inhibitory immune receptors, crucial for maintaining peripheral tolerance and regulating T cell effector functions. Its canonical ligands, PD-L1 and PD-L2 exhibit distinct expression profiles, with PD-L1 being broadly expressed across hematopoietic and nonhematopoietic tissues, while PD-L2 expression is largely limited to professional APCs. The spatial and temporal regulation of these ligands is critical for PD-1-mediated immune homeostasis (Keir et al, 2006). In this study, we identify E-cadherin as a hitherto unrecognized binding partner for PD-1, expanding the repertoire of PD-1 ligands beyond the classical B7 family.

E-cadherin, a cell adhesion molecule expressed on epithelial cells, has been reported to have immunomodulatory functions through its interaction with KLRG1 and in directing tissue-specific lymphocyte homing via CD103 binding. This has shed light on the epithelial-immune system interplay and the implications of such interactions in physiological settings. However, the interaction of E-cadherin with PD-1 opens another dimension to the intricate network of regulations in the immune system.

Surface plasmon resonance-based interaction study revealed that both murine and human E-cadherin EC1 (E-cad) binds PD-1 with micromolar affinity comparable to that of PD-L1. This interaction was further validated in cell-based assays where a tetramerized fluorophore-conjugated E-cad probe could bind to murine and human T cells, with binding intensity proportional to PD-1 expression on these cells. Functionally, engagement of PD-1 by E-cad resulted in diminished T cell activation, proliferation, and cytokine production, establishing E-cad as a functional inhibitory ligand of PD-1. Importantly, both binding and functional inhibition was completely abrogated in PD-1 KO T cells, thus confirming the participation of PD-1 in this novel interaction.

Molecular interface analysis revealed that E-cadherin engages PD-1 through its N-terminal residues, which are classically involved in homophilic association of E-cadherin but here mediate a heterophilic interaction with PD-1. Alanine substitution of key N-terminal residues of E-cadherin (W2, I4, P5, and P6) markedly reduced PD-1 binding and impaired the ability of E-cad to suppress IL-2 production by activated T cells. Complementary mutagenesis of PD-1 identified residues that contribute to E-cadherin binding and partially overlap with the PD-L1 interaction surface. Together, these findings support a model in which E-cadherin engages PD-1 through a partially overlapping but distinct interface, enabling ligand-specific modulation of PD-1 signalling.

Transcriptomic profiling of PD-1^+^ CD4^+^ T cells activated in the presence or absence of E-cad revealed a distinct gene expression program characterized by upregulation of KLF2 and its downstream targets S1pr1 and Sell, alongside suppression of IL-2. Differential gene expression study followed by Gene Ontology and pathway enrichment deduced that upon treatment with the novel ligand, CD4^+^ T cells showed downregulation in cytokine response pathways, which was validated by observed reduction in IL-2 and IFN-g expression. Analysis of protein-protein interaction networks using STRINGDB led to the discovery of a network hub centred around key genes like *S1pr1*, *Klf2*, *Sell*, *Bcl2* etc., which are involved in T cell migration and trafficking, survival, and generation and maintenance of regulatory phenotype.

KLF2 acts as a central transcriptional regulator of CD4^+^ T cell behavior, directly activating *S1pr1* and CD62L promoters to control T cell trafficking (Bai et al., 2007). Moreover, KLF2 regulates effector differentiation (Lee et al, 2015) and specifically supports the development of induced regulatory T cell development through direct FOXP3 transcriptional regulation. and maintenance of immune tolerance (Pabbisetty et al., 2014, 2016).

The functional consequences of S1PR1 upregulation are context dependent. While S1PR1 signaling can limit regulatory T cell differentiation in lymphoid tissues by antagonizing TGF-β-signaling (Liu et al., 2009; Liu et al, 2010), it has also been implicated in promoting regulatory T cell trafficking and survival in tissue microenvironments through STAT3– and BCL2-associated pathways (Priceman et al., 2014; Dixit et al., 2024). The coordinated upregulation of *Klf2*, *S1pr1*, and *Bcl2* in E-cad-treated T cells is therefore consistent with a restrained, survival-favored, and regulatory-biased transcriptional state. In agreement with this, prolonged treatment of CD4^+^ T cells with activating stimuli (anti-CD3 and anti-CD28 mAbs) in presence of E-cad, resulted in differentiation of FOXP3^+^ TGF-β^+^ regulatory T cells. Furthermore, the PD1^+^ CD4^+^ T cells when cocultured with the PD-L1^lo^, E-cadherin^hi^ triple-negative breast cancer cell line 4T-1, upregulated FOXP3 expression, independently of PD-L1: PD-1 interaction. This shows that E-cadherin: PD-1 interaction may be acting as a checkpoint in tumor-immune cell interaction, and warrants future in-depth studies in the tumor-microenvironment. It is to be noted here that alternatively activated macrophages are reported to express E-cadherin and can thereby participate in heterotypic interactions with CD103^+^ and KLRG1^+^ immune cells (Van den Bossche et al., 2009). Given that tumor-infiltrating macrophages (TAMs) are often of the alternatively activated phenotype, it is worth studying whether these TAMs express E-cadherin and whether such cells can regulate the tumor-specific T cells via the E-cadherin: PD-1 pathway.

Broadly, in lieu of its abundant expression on epithelial cells, in tissue settings with limited PD-L1 expression, there is a possibility that E-cadherin: PD-1 interactions may contribute to local immune regulation. We propose that following the resolution of infection or inflammation, E-cadherin-expressing tissues on the epithelium, typically characterized by low basal PD-L1 expression, may interact with the PD-1 receptor expressed on the peripheral or memory T cells to attenuate residual effector activity thus contributing to the maintenance of peripheral tissue tolerance. The identification of E-cad as a PD-1 ligand introduces a new dimension to the immunoregulatory interactions in the PD-1 signaling network and expands the functional repertoire of E-cadherin beyond its established role in cell adhesion. Together, these findings compel a revised understanding of how classical adhesion molecules can interface with immune checkpoint pathways to modulate T cell activation and tolerance.

## Method

### Expression and purification of recombinant proteins

The membrane distal ectodomain (EC1) of mouse E-cad (Uniprot ID: P09803) (E-cad) was cloned between the *Nde*I and *Hind*III restriction sites of the pNIC-28 Bsa4 vector. The N-terminal IgV domain of mouse PD-1 (Uniprot ID: Q02242). was cloned between the *Bam*HI and *Nde*I sites of the pET3a vector. Both constructs were transformed into the the *E. coli* BL21 (λDE3) strain and cultured in Luria-Bertani broth (Miller) at 37 °C until mid-log phase (OD ≈ 1.0). Protein expression was induced with 1 mM IPTG for 6 h at 37 °C, yielding inclusion bodies. Inclusion body isolation and washing were performed as described previously (Dash et al, 2022; Lázár-Molnár et al, 2017).

The fast dilution method was used for refolding as described earlier (Zhang et al., 2002). The solubilized inclusion bodies of E-cad and PD-1 were injected into a refolding buffer containing 400 mM Arginine hydrochloride, 5 mM reduced glutathione, 0.5 mM oxidized glutathione, 1 mM EDTA, and 100 mM Tris-HCl (pH 8.0) at 4 °C with constant stirring. Final purification was done by size exclusion chromatography using a HiLoad 16/600 Superdex 200 column (ÄKTAprime plus, GE Healthcare) with HBS-ET buffer (10 mM HEPES (pH 7.4), 150 mM NaCl, 3 mM EDTA, and 0.005% (v/v) Tween-20 (Sigma-Aldrich).

Also, the membrane distal first two ectodomains (EC1-2) of mouse E-cad (Uniprot ID: P12830) were cloned between the *Nde*I and *Hind*III restriction sites of pNIC-28 Bsa4 vector and expressed using the protocol discussed above. For E-cad EC1-2 purification, HBST buffer containing 3 mM CaCl_2_ was used as the running buffer (Dash et al., 2024). The fractions were collected and analysed for purity by SDS-PAGE and stained with Coomassie Brilliant Blue.

Similarily, the N-terminal ectodomain (EC1) of human E-cad (residues from 155 to 262, Uniprot ID: P12830) was cloned between the NdeI and HindIII restriction sites of pET27b vector. The IgV domain of human PD-1 (residues from 33 to 148, Uniprot ID: Q15116) was cloned between BamHI and NdeI site of pET3a vector. The constructs were expressed, refolded and purified by size exclusion chromatography as described above. The fractions were collected and analysed for purity by SDS-PAGE.

### Surface Plasmon Resonance

The interaction of E-cad and PD-1 was analyzed through SPR experiments using Biacore T200 (GE Healthcare) at 25 °C. Purified PD-1 was immobilized as the ligand on the surface of a Series S CM5 chip (GE Healthcare) using the amine coupling method, to a final response of 493 response units (RU). The membrane-distal ectodomain (EC1) of E-cad (E-cad) was injected at varying concentrations over the immobilized ligand at 30 μL min^−1^ for 60s with HBS-ET as the running buffer to observe the association. The proteins were allowed to dissociate in the running buffer. After each experiment cycle, surface regeneration was achieved by injecting 10 mM glycine (pH 2.5) for 30 seconds. The interaction of PD-1 with PD-L1 IgV was also investigated by injecting varying concentrations of PD-L1 onto the immobilized PD-1 using the same protocol. The E-cad EC1-2 (analyte) was injected at varying concentrations over the immobilized PD-1 at 30 μl/min for 60s with HBST^+^CaCl_2_ as the running buffer to observe the association. The proteins were allowed to dissociate in the running buffer. After each experiment cycle, surface regeneration was achieved by injecting 10 mM glycine (pH 2.5) for 30 seconds. Similarly, a reverse experiment was carried out where E-cad EC1-2 was immobilized as the ligand to a final response of 525 RU, and PD-1 was injected at varying concentrations.

To study the kinetics of human E-cad and PD-1 interaction, purified PD-1 was immobilized as the ligand on the surface of a Series S CM5 chip using amine coupling method, to a final response of 1043 response units (RU). Human E-cad protein (analyte) was injected at varying concentrations over the immobilized ligand at 30μl min^−1^ for 60s and the response was recorded for association phase. The proteins were allowed to dissociate in the running buffer for 120s. After each cycle of experiment, regeneration of the surface was achieved by injecting 10 mM glycine (pH 2.5) for 30 seconds.

All the experiments were performed in duplicates, and all the obtained responses were reference-subtracted from the blank immobilized surface to exclude contributions from nonspecific interactions of the analytes to the chip. The results were analyzed using BIA evaluation Software 2.0. The sensograms obtained for each concentration-dependent analysis were fitted to a 1:1 interaction model by global fitting to obtain the equilibrium dissociation constant (K_D_) for the interaction under study.

### Preparation of fluorophore-conjugated E-cad tetramer

The EC1 domain of E-cad was cloned into a modified pNIC-28-Bsa4 vector containing a C-terminal AviTag™ for BirA-mediated biotinylation (Basak et al., 2020). The protein was expressed as inclusion bodies, refolded, and purified by size-exclusion chromatography in TBS buffer (20 mM Tris-HCl, 150 mM NaCl, pH 7.4), with purity assessed by SDS-PAGE (Supplementary figure 5a and 5d). Purified E-cad EC1-Avi (40 µM) was biotinylated in a 500 µl reaction containing D-biotin, BirA, MgCl, and ATP in the TBS buffer at 30 °C for 1 h with gentle shaking. The biotinylated protein was purified by size-exclusion chromatography, saturated with streptavidin, and biotinylation efficiency was assessed by an SDS-PAGE gel-shift assay (supplementary figure 5 b, c and e, f) (Fairhead and Howarth, 2015).

### Mice and Cell line

BalB/c and OT-1 mice were procured from the National Institute of Nutrition (NIN), Hyderabad, India and The Jackson Laboratory, USA respectively. Animals were maintained in the central animal research and housing facility with food and water ad libitum. The experiments were conducted in 8- to 12-week-old mice. All experiments were conducted in accordance with the guidelines established by the Institutional Animal Ethical Committee (IE-06/GM-SMST/1.23), IIT Kharagpur. B16-F10 Ova cells were cultured according to ATCC protocols. PD-1 KO spleens were a kind gift from Prof. Arlene Sharpe’s lab at Harvard Medical School. The murine breast cancer cell line 4T1 was a gift from Prof. Jayashree Das Sharma (IISER Kolkata) and was cultured in RPMI-1640 supplemented with 10% NuSera synthetic serum (Himedia) at 37 °C in 5% CO.

### Healthy human donors for PBMC

Peripheral blood from healthy adult donors (18-40 years of age) was obtained by venous puncture and collected into EDTA-coated vacutainer after obtaining informed consent. The study was approved by the Human Ethics Committee of Indian Institute of Technology Kharagpur (Kharagpur, India).

### Isolation and culture of CD4^+^ and CD8^+^ T cells

Splenic CD4^+^ and CD8^+^ T cells were isolated from BalB/c mice (8-12 weeks old) by magnetic separation using a CD4^+^ T cell isolation kit (Biolegend). CD8^+^ T cells were isolated from the splenocytes of 6–10-week-old OT-1 mice using a CD8^+^ T cell isolation kit (Biolegend). The cells were stimulated with 1μg/ml plate-bound purified anti-mouse CD3 antibody (BD Biosciences) and 0.5μg/ml soluble anti-CD28 antibody (BD Biosciences) and cultured in vitro in the presence or absence of plate-bound mouse E-cad protein in complete RPMI media (10% FBS) for 48 hours. Similarly, mouse PD-L1 IgV protein was used as a positive control in the experiment.

### Isolation and culture of Human peripheral CD4^+^ T cells

Collected blood was diluted using 2mM EDTA in PBS (pH 7.2) at 1:5 ratio and layered carefully on top of 15ml of Ficoll-Paque PLUS gradient media (17144002, Cytiva) in a dropwise manner at room temperature. Followed by gradient separation at 400xg for 45 minutes at 200C without deceleration which provided the PBMCs as a buffy layer between plasma and ficoll-plaque. CD4^+^ T cells were isolated from the PBMCs by magnetic sorting using Human CD4^+^ T cell isolation kit (130-096-533, Miltenyi Biotech) as per manufacturer’s instruction). The cells were stimulated with 5μg/ml plate-bound purified anti-mouse CD3 antibody (Clone: OKT3, Invitrogen) and 1μg/ml soluble anti-CD28 antibody (Clone: CD28.2, Invitrogen) and cultured in vitro in the presence or absence of plate-bound human E-cad protein in complete RPMI media (10% FBS) for 72 hours. Similarly, human PD-L1 IgV protein was used as a positive control in the experiment.

### Flow cytometry

Splenic CD4^+^ and CD8^+^ T cells were isolated and cultured as described above. The cells treated as above were harvested at indicated time points and preincubated with anti-CD16/CD32 (Fc block) (clone: 2.4G2, BD Biosciences) to prevent nonspecific binding. This was, followed by staining the cells with fluorophore-conjugated monoclonal antibodies(mAb) against:CD4 (FITC) (clone: GK15, BD Biosciences), CD4-PercP (Clone: RM4-5, BD Biosciences); CD8-FITC (Clone: 53–6.7, BD Biosciences); PD-1 (APC) (Clone: J43, BD Biosciences), KLRG1 (APC) (Clone: 2F1, BD Biosciences), E-cadherin (Alexa-Fluor 647) (Clone: DECMA-1, BD Biosciences) and CD62L (APC) (Clone: MEL-14, BD Biosciences). For expression of surface markers on CD4^+^ T cells, Alexa-Fluor 647 rat IgG1, κ (RTK2071, Biolegend) and APC hamster IgG2, κ (B81-3, BD PharmingenTM) was used at the same concentration as anti-E-cadherin Alexa-Fluor 647 and Anti-PD-1 APC/anti-KLRG1 APC antibody, respectively. The CD4^+^ and CD8^+^ T cells were stained for PD-1, KLRG1 and E-cadherin expression, and a fluorophore-labelled E-cad tetramer, as required for individual assays.

To assess activation, both CD4^+^ and CD8^+^ T cells were stained with antibodies against CD25 (PE-Cy7) (Clone: PC61, BD Biosciences) and CD69 (PE-CF594) (Clone: H1.2F3, BD Biosciences) along with lineage markers. Cells were also counter-stained with fixable viability Stain 510 (BD Biosciences) according to the manufacturer’s instructions.

For intracellular transcription factor staining, cells were treated with Brefeldin A for 5 h to stop the release of the cytokine in the culture medium. Subsequently, the cells were stained with CD4-FITC (clone: clone: GK15, BD Biosciences) and CD25-Pecy7 (Clone: PC61, BD Biosciences), fixed and permeabilized with cytofix/cytoperm™ solution kit (BD Biosciences), followed by staining with anti-FOXP3 (Clone: MF23, BD Biosciences).

Similarly, after the described incubation time period is over, human peripheral CD4^+^ T cells were collected and preincubated with Human Fc block (clone: FC1, BD Biosciences) and then stained with fluorophore conjugated antibody against marker of interest. The primary antibodies used are anti-human CD279 APC (Clone: MIH4, BD Biosciences), anti-mouse/human E-cadherin AlexaFluoro647 (Clone: DECMA1, Biolegend), anti-human CD25 PE (Clone: M-A251, BD Biosciences) and anti-human CD69 PECy7 (Clone: FN50, BD Biosciences).

Flow cytometric analysis was performed on a BD LSR Fortessa cytometer, and data were analyzed using FlowJo v10 software. The gating strategy for the flow cytometry staining experiments are shown in detail in the Supplementary figure 6.

### ELISA

The cell-free culture supernatants collected from each treatment condition, as described above, were analysed for the presence of Interleukin-2 (IL-2) (Mice: DY402, Human: DY202, R&D Biosystems) and Interferon-gamma (IFN-γ) (Mouse: DY485, R&D Biosystems) by ELISA kits using manufacturer’s instruction.

### BrdU cell proliferation assay

The proliferation of CD4^+^ and CD8^+^ T cells upon treatment with E-cad was investigated by determining the level of BrdU incorporation in the cells using the BrdU proliferation assay kit. Briefly, the BrdU labeling reagent was added to the cells 16 h prior to the culture end-point, and the proliferative capacity of the cells was determined by Cell Proliferation ELISA, BrdU kit (Roche).

### LDH cytotoxicity assay

To investigate the inhibitory effect of E-cad on cytotoxic CD8^+^ T cells, OT-1 CD8^+^ T cells were first stimulated with the anti-CD3/anti-CD28 antibody cocktail for 96h to allow for CTL differentiation. Following this, the effector cells were harvested and cultured in the presence of plate-bound E-cad for an additional 48 hours. The CTLs were then co-cultured with antigen-specific target B16-F10 OVA cells at a 1:1 effector: target ratio for 6 hours, followed by assessment of LDH release by the target cells. LDH release was quantified by calculating the percent cytotoxicity using the CyQUANT™ LDH Cytotoxicity Assay Kit (Invitrogen), according to the manufacturer’s instructions. The cytotoxic effect of PD-L1 was also assessed using a similar protocol. The formula for calculating percent cytotoxicity is given below: %Cytotoxicity= (Experimental LDH activity-Target cell spontaneous activity-Effector cell spontaneous activity)/(Target cell maximum activity-Target cell sponatneous activity)

### RNA-seq and Bioinformatics Analysis

Magnetically sorted splenic CD4^+^ T cells were pooled from three mice and seeded into two independent culture replicates for each culture condition (stimulated with anti-CD3/anti-CD28 in the presence or absence of E-cad EC1or PD-L1 (30 µg/ml) for 48 h). RNA was isolated independently from each culture replicate and subjected to transcriptomic analysis. RNA isolation and ribodepletion-based Illumina sequencing were performed by PDxRL Pvt. Ltd. (Kolkata, India). The resulting count matrix was used for downstream analyses. Key pathway-level findings were independently validated by functional and phenotypic assays.

### Dimensionality reduction by principal component analysis

Bulk RNA sequencing data of E-cad treated, PD-L1 treated and antibody treated T cell samples were extracted. Principal Component Analysis (PCA) was conducted using the prcomp function in R to understand the gene expression pattern of two differentially treated T cell samples along with antibody treated T cell samples (Control). Euclidean distances among different samples were calculated to assess the clustering of samples from different conditions at different locations in low dimensional embeddings.

### Differential gene expression and Gene ontology enrichment analysis

As samples from different conditions including control (Antibody treated T-cell samples) showed distinct gene expression pattern in low dimensional embeddings of PCA, differential gene expression analysis was performed. DESeq2 (v1.40.2) (Love et al., 2014) package of R was used to perform differential gene expression analysis. Genes with log_2_ fold change log_2_ fold change > 1 or < −1 and p-adjusted value < 0.05 (Benjamini-Hochberg method) were considered as significantly upregulated and downregulated genes.

Gene ontology enrichment analysis of significant differentially expressed genes was performed using ClusterProfiler in R. Gene Ontology (GO) terms of biological processes and molecular functions have been checked. For each sample, pathways that showed p-adjusted <0.05 (Benjamini-Hochberg) were considered as significantly enriched pathways.

### Western Blot

Mouse splenic CD4^+^ T cells were stimulated with an αCD3 and αCD28 antibody cocktail as described above in the presence or absence of 30ug/ml mouse recombinant E-cad EC1 protein, for 48hours. Protein extraction was performed using RIPA buffer (88370, SRL) supplemented with complete protease inhibitor cocktail (11697498001, Roche) to lyse whole cells. The extracted protein concentration was measured using the BCA protein assay kit (A65453, Thermo Scientific), followed by Western blot. Briefly, 10ug per sample was loaded in SDS-PAGE gel and the transfer was performed on nitrocellulose membrane in wet transfer system overnight at 30V. After transfer, the blot was blocked using 5% BSA in PBS for 3 hours, followed by incubation with primary antibody (anti-KLF2 rabbit polyclonal antibody; Abclonal; 61741T, anti-β-actin Rabbit polyclonal; Abclonal; AC026) diluted in 1% BSA in PBST overnight. Goat anti-rabbit-HRP conjugated antibody diluted in 1% BSA in PBST was used as a secondary antibody (170-6515, Bio-Rad) and developed with SuperSignal West Pico PLUS chemiluminescent substrate (34577, Thermo Scientific), and the image was captured in a Bio-Rad ChemiDoc MP imaging system. The analysis was performed using ImageJ software.

### Co-culture assay

αCD3 and αCD28 antibody cocktail-activated CD4^+^ T cells were co-cultured with pre-attached 4T1 cells in the presence of 10ug/ml αPD-L1 antibody and its isotype control for 24 hours. After incubation, CD4^+^ T cells and the 4T1 cells were collected to be stained for respective antibodies. CD4^+^ T cells were checked for CD25 and FOXP3 expression using surface and intracellular staining, respectively. Meanwhile, 4T1 cells were stained for E-cadherin and PD-L1 expression. All the staining was performed using the method described above.

### Molecular modelling followed by mutational analysis of E-cad: PD-1 binding interface

The interaction interface between PD-1 and E-cad was predicted using the Alphafold3 multimer modelling platform. The top-predicted models were selected for further analysis, and the representative PD-1: E-cad complexes were visualized using PyMOL. Based on the analysis, key residues of E-cad and PD-1 at the heterodimer interface were selected for site-directed mutagenesis.

The point mutants of E-cad and PD-1 were generated using the QuickChange XL site-directed mutagenesis kit (Agilent Technologies), with their corresponding wild-type constructs as the template. The mutants were expressed in E. coli BL21 (DE3) cells, refolded, and purified by following the established protocol for the wild-type proteins. The purified mutant proteins were run on a 15% SDS-PAGE gel and further subjected to SPR experiments and functional assays to assess the importance of these residues for the interaction.

## Statistical Analysis

All experimental data were validated by using multiple biological replicates. GraphPad Prism was used to perform statistical analysis. p-value values were calculated using t-tests or one-way ANOVA, as per the requirements and statistical significance was indicated as *p < 0.05, **p < 0.01, ***p < 0.001, and ****p < 0.0001.

## Acknowledgement

The authors thank the Scheme for Translational and Advance Research in Sciences (STARS), Government of India (MoESTARS/STARS-2/2023-0284) to GM for funding the work. PK, PSM, SD acknowledge the Ministry of Education (MoE), Govt. of India, for fellowship. SG acknowledges PMRF for fellowship. The authors also acknowledge the Central Research Facility of IIT Kharagpur for SPR and Mass Spectrometry facilities. The authors thank the server facility supported by funding from the Ministry of Science and Technology grant 1435 BT/PR40175/BTIS/137/41/2022, Department of Biotechnology (DBT), Govt. of India, for performing computational analysis.

The authors thanks Prof. Arlene Sharpe for the spleens from PD-1 knockout mice and for critical reading of the manuscript.

## Author contributions

Puja Kumari: Designing and performing research, data analysis, writing original draft, PSM: performing and designing research, data analysis, writing draft, SD: analysis of transcriptomics data, bioinformatics; SG: designing and performing structural studies; SS: experiments with human PBMC-derived T cells; RD: supervision of transcriptomics data analysis, reviewing and editing of manuscript; DS: conceptualization and designing, supervision of biophysical studies, reviewing and editing of manuscript; GM: conceptualization and designing, funding acquisition, analysis and supervision, writing of manuscript.

