## Supplementary data for "E-cadherin engages PD-1 to suppress T cell functions and drive regulatory T cell differentiation"

Supplementary Figures

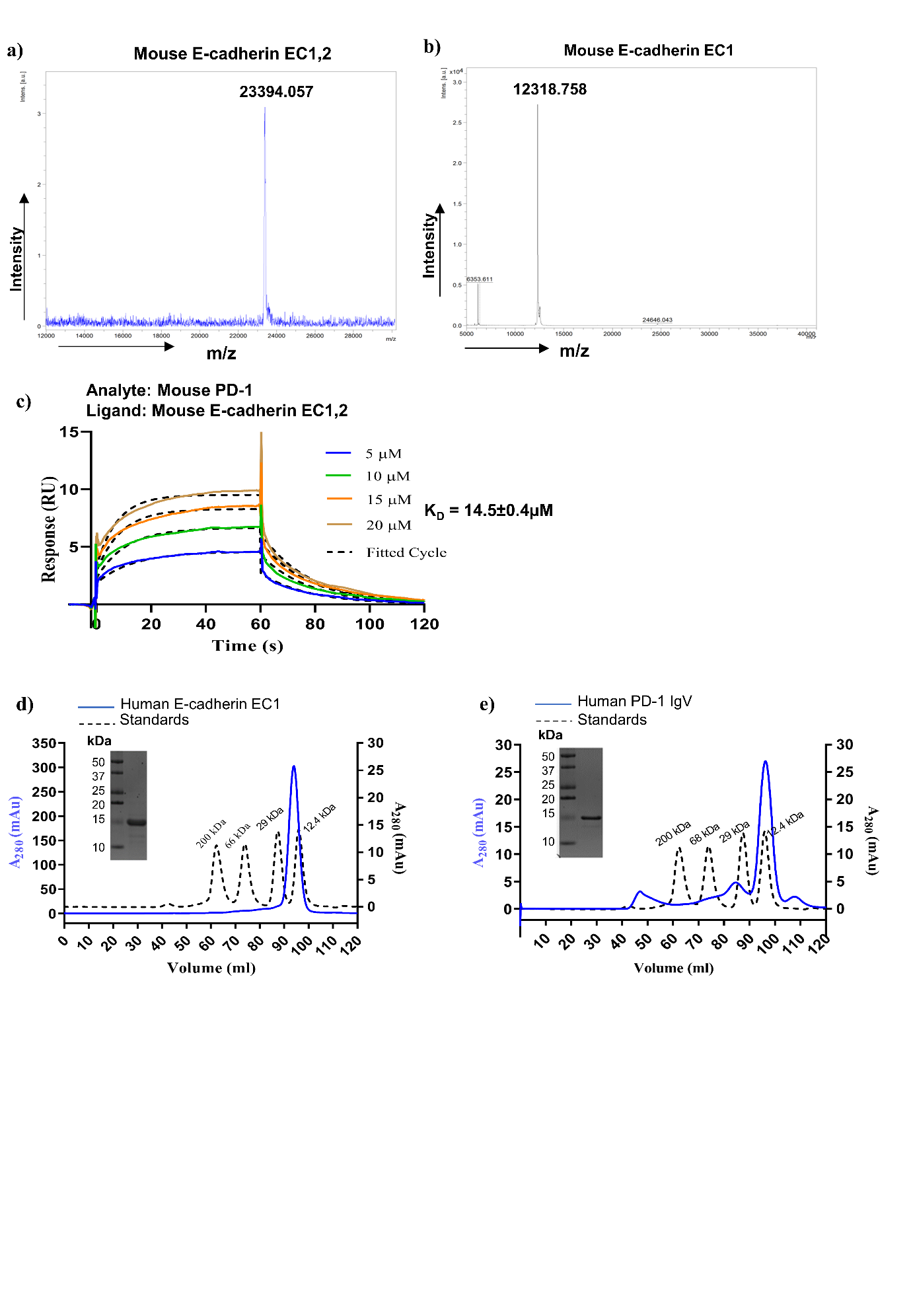

Supplementary figure 1. (a, b) Mass spectrometry of purified E-cadherin EC1-2 and mouse E-cadherin EC1. c. SPR based interaction studies shows a concentration-dependent increase in binding of PD-1 injected on the immobilized E-cadherin EC 1-2. The obtained sensorgrams were fitted to 1:1 binding model and the K_D_ for the interaction was calculated to 14.5 ± 0.4µM. (d,e) The purification profiles of human E-cadherin EC1 and human PD-1 IgV shows a well-refolded, monodisperse peak respectively. The SDS-PAGE gel suggests the protein is pure.

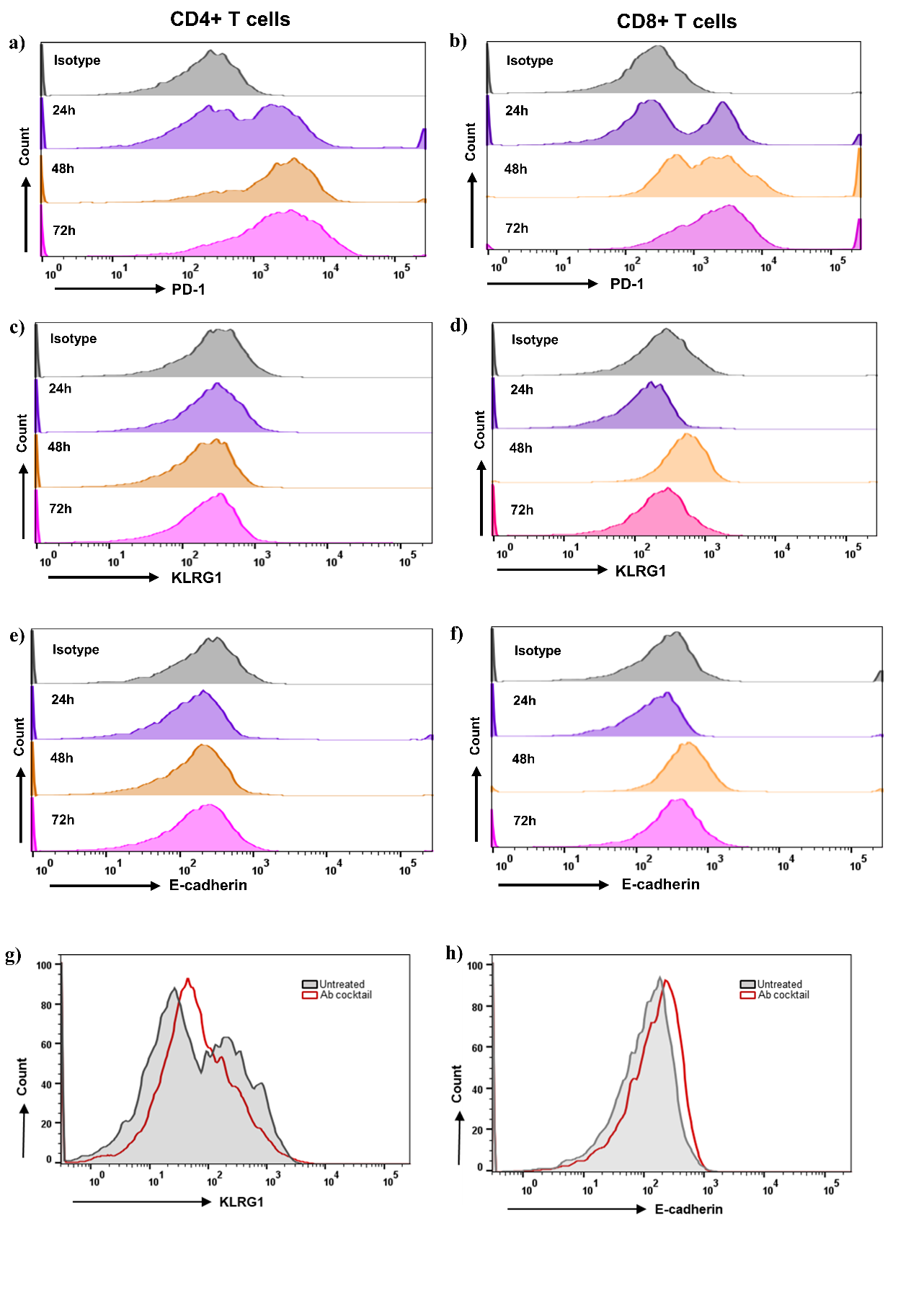

Supplementary figure 2. (a-f) Purified splenic CD4+ and CD8+ T cells were activated with anti-CD3 and anti-CD28 mAbs at the indicated time-points. PD-1, KLRG1 and E-cadherin expression were assessed via flow cytometry at 24, 48 and 72h respectively. (g,h) Representative histogram showing purified human PBMCs CD4^+^ T cells stimulated with anti-CD3 and anti-CD28 antibody cocktail and assessed for KLRG1 and E-cadherin expression at 72h.

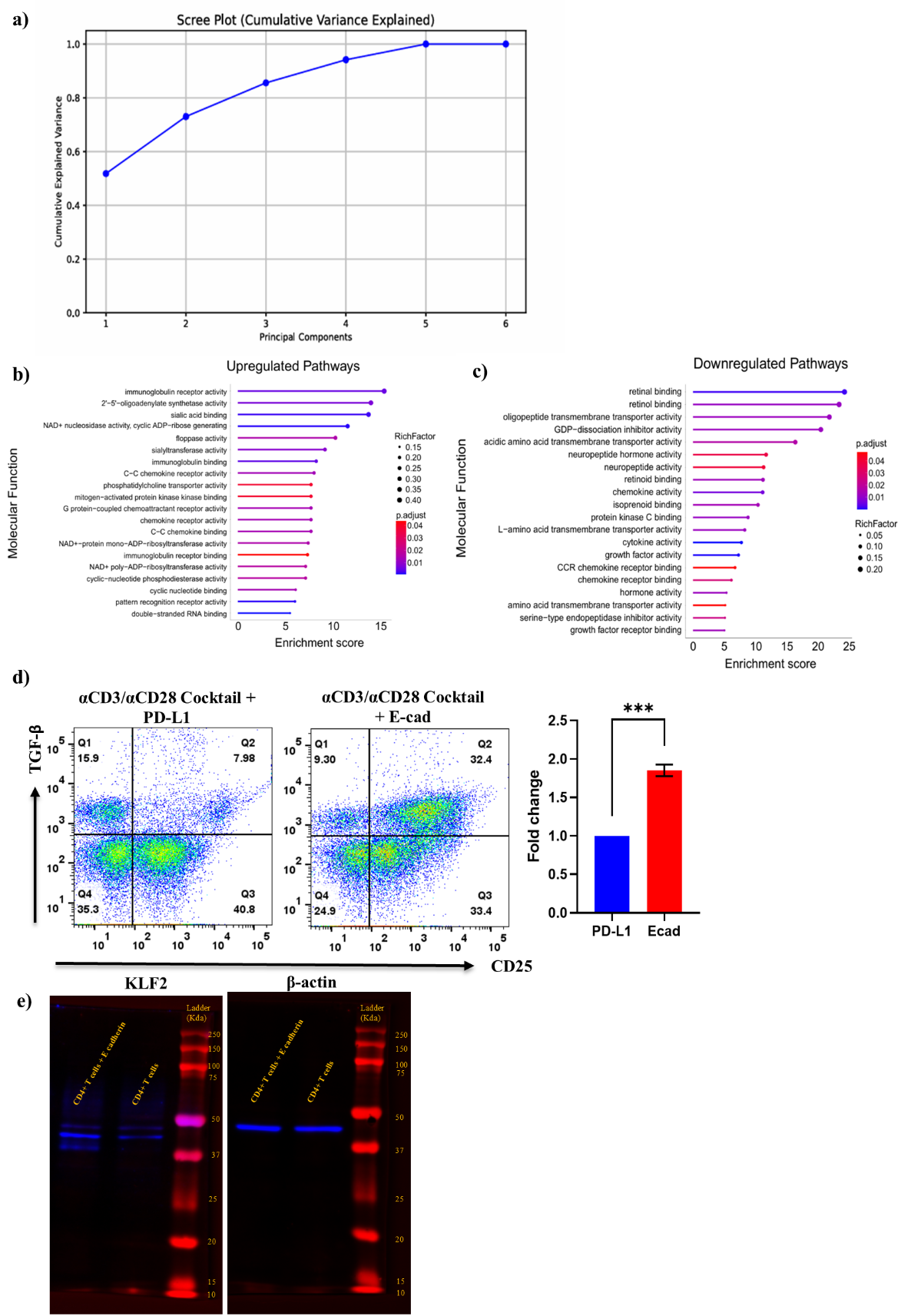

Supplementary figure 3: (a) Scree plot showing cumulative variance explained by each principal component. (b) & (c) Top 20 significantly enriched (p-adjusted <0.05) up and downregulated molecular functions (MF) in E-cad treated samples. Enrichment score in x-axis shows the fold enrichment of these pathways and the pathways are colored according to their significance (p-adjusted, Benjamini-Hochberg). Rich factor indicates the ratio between the number of genes from our dataset to the number of genes that are associated with that pathway in the GO database. (d) Purified CD4^+^ T cell treated with anti-CD3/anti-CD28 antibody cocktail in presence of E-cad or PD-L1 protein for 96h, TGF-β expression was measured using Flow cytometry. (e) Full-length, unprocessed Western blot images corresponding to the data shown in Figure 5. Immunoblot on the left panel shows KLF2 and the corresponding loading control, β-actin in the right panel. Both images are shown in raw composite form. Molecular weight markers (kDa) are indicated on the left lanes of all the blots.

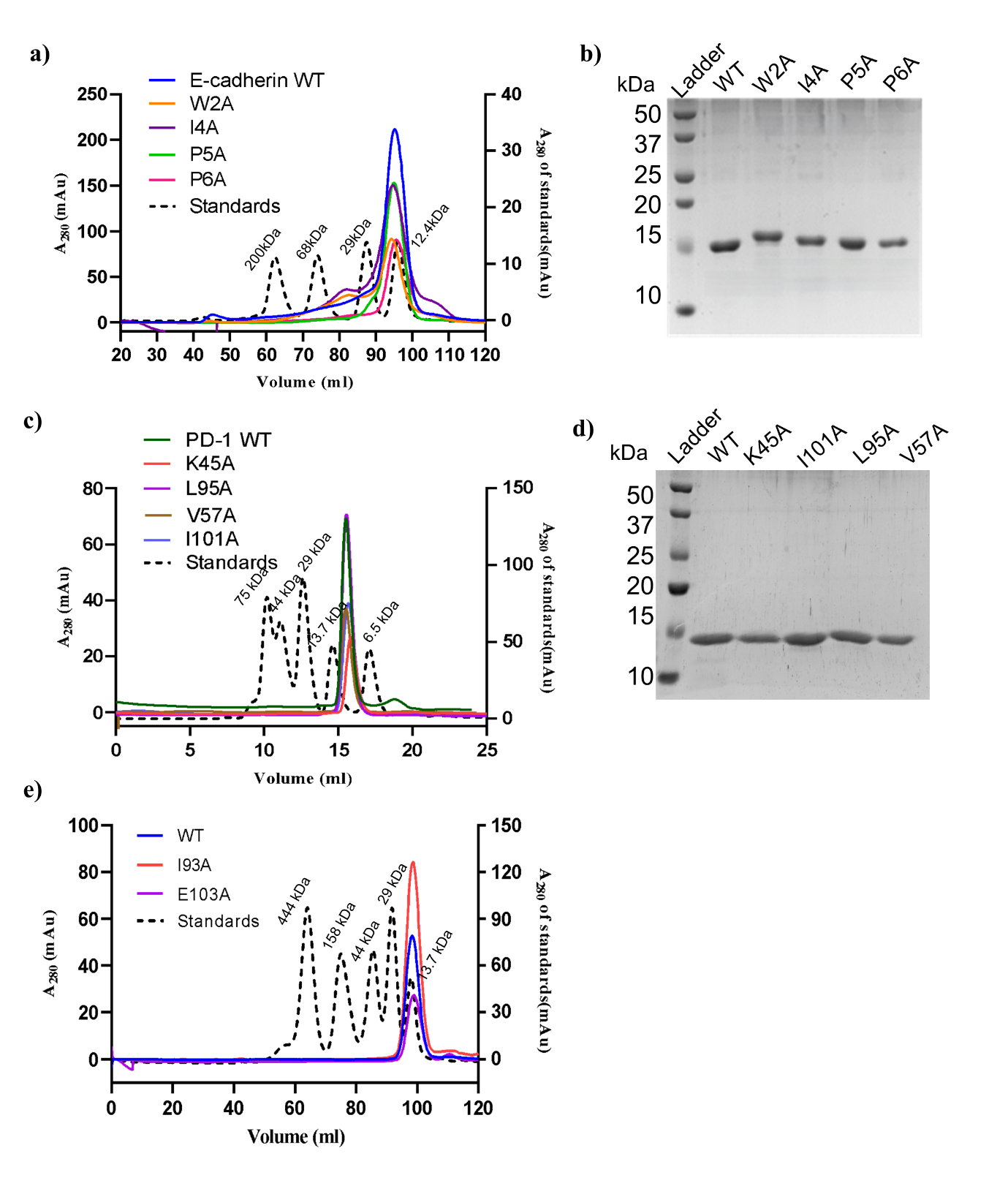

Supplementary figure 4. (a,b) SDS-PAGE gel image of purified E-cad and PD-1 wild-type and mutants respectively are shown (right lane) with the molecular weight standards (left lane). (c) The PD-1 mutants I93A and I101A were purified using size exclusion chromatography with the proteins eluting as a monodisperse population. Molecular weight standards are also shown (dotted lines) with their molecular weights labeled on top of each peak. (d) SPR based binding analysis of the PD-1 mutants on the immobilized E-cad sensor chip shows a similar or no decrease in response as compared to the wild-type protein.

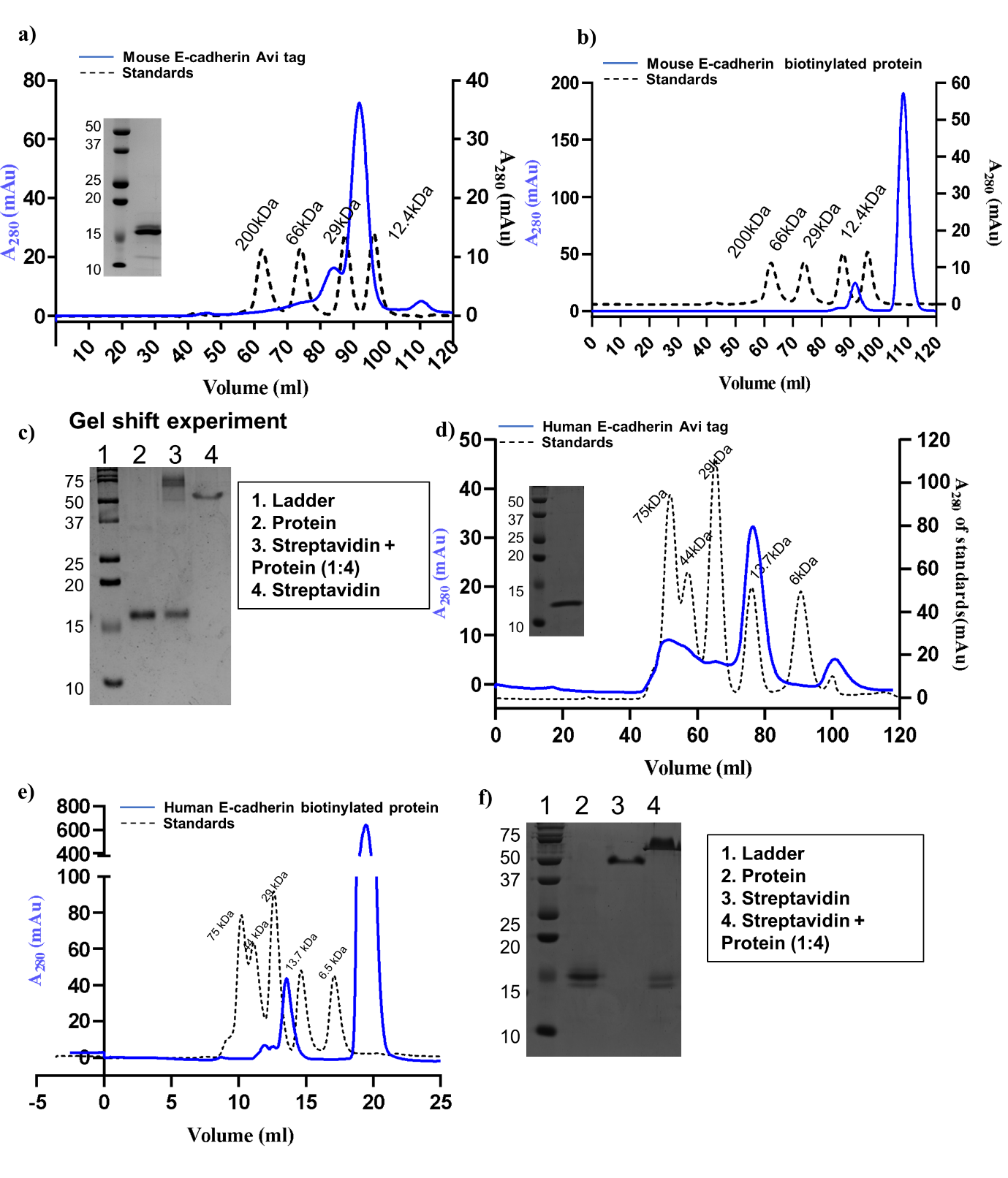

Supplementary figure 5: (a,d) The size exclusion chromatogram for the purified mouse and human E-cad-Avi suggests a monodisperse peak followed by SDS-PAGE that suggests pure protein. (b,e) The size-exclusion chromatogram for the purified biotinylated mouse and human E-cad-Avi suggests a monodisperse peak. (c,f) Gel shift assay was performed for analysing the efficiency of biotinylation of the Avi tagged proteins. Free streptavidin and free E-cad-Avi were loaded on a 15% SDS-PAGE and compared with a biotinylated mouse and human E-cad-Avi incubated with streptavidin and loaded on the same gel. For the biotinylated protein samples incubated with streptavidin, the free protein bands were found to be shifted as they bound to streptavidin implying successful biotinylation.

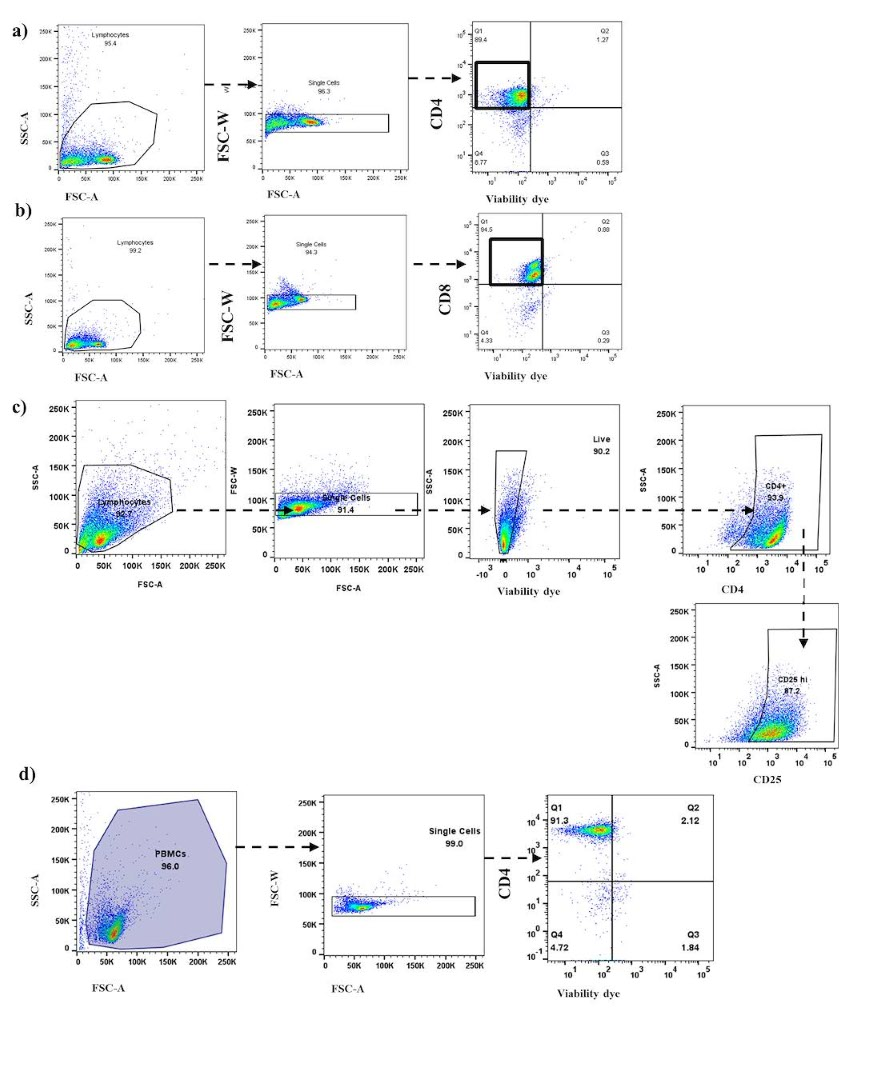

Supplementary figure 6. (a,b) Lymphocytes were first gated on forward and side scatter properties. Following exclusion of doublets, CD4^+^ and CD8^+^ T cells were defined as CD4-PerCP+ or CD8-FITC+ and fixable viability dye negative events. The gated CD4^+^ or CD8^+^ T cell populations were subsequently analysed for the expression of different surface markers and binding assays as shown in Fig. 2, 3 and 4. (c) Cocultured CD4^+^ T cells were first gated on forward and side scatter properties followed by doublet discrimination and Live gating on negative population stained with fixable viability dye. The live cells were further gated for CD4^+^ FITC stain for CD4^+^ T cells and then CD25 PECy7 gate for CD25^hi^ CD4^+^ T cells population to be used for coculture studies, as presented in Fig. 6. (d) Flow cytometric gating strategy for analysis of human CD4^+^ T cell population. After doublet discrimination from purified CD4^+^ T cell population, CD4^+^ PE-CF594+ and viability dye negative cells were selected as live CD4^+^ T cells. These cells were further analysed for expression of different surface markers and binding experiments, as presented in Fig. 2 and 3.
